# PILOT: Calibration-free online SSVEP decoding at unseen frequencies with population stimulus priors

**DOI:** 10.64898/2026.12.07.772147

**Authors:** Jincheng Hu, Jiaxin Li, Ping Xie, Sha Wang, Mengchen Liu, Guoqian Jiang

## Abstract

High-speed steady-state visual evoked potential (SSVEP) brain–computer interfaces usually require calibration for every new user and stimulus set. Without calibration, cross-subject decoders exploit other users’ data but cannot recognize frequencies absent from them, whereas online adaptation handles any frequency but ignores such data and is initialized with canonical correlation analysis (CCA) pseudo-labels, mostly incorrect at short windows. We study doubly-unseen online (DUO) decoding, where the user and some frequencies are new, and propose PILOT (Population-prior-Informed Labeling for Online Transfer), a plug-in framework introducing a population prior from previous users into an existing online method, the host. The prior, pCIR, shares a spatial filter and an impulse response across users and stimuli, generating templates for unseen frequencies between seen ones. PILOT decodes from the first trial and concurrently adapts the prior to the user with unlabeled trials. The adapted prior, pCIR-OA, replaces CCA as the pseudo-label source for host updates and contributes to each decision through score fusion. In offline causal replays of five public datasets with 317 subjects, PILOT raised the unseen-target accuracy of three hosts at 0.5 s by 1.8 to 32.8 percentage points, significantly in 14 of 15 comparisons, and their information transfer rate (ITR) by 8.7 to 82.0 bits/min (all *p <* 0.006). A PILOT variant was the most accurate method on every dataset. Under causal dynamic stopping, PILOT raised the ITR of the three hosts by 2.0 to 36.0 bits/min (*p ≤* 0.020 in 14 of 15 comparisons), and a PILOT variant again ranked first on every dataset.

## 1. Introduction

A brain–computer interface (BCI) establishes a direct communication pathway between the brain and external devices without relying on peripheral nerves and muscles [1]. Among non-invasive paradigms, the steady-state visual evoked potential (SSVEP) is widely used because it offers a high signal-to-noise ratio and a high information transfer rate (ITR) and requires little user training. In an SSVEP-based BCI, each target flickers at a distinct frequency and phase, and the electroencephalogram (EEG) recorded over the visual cortex is entrained to the attended stimulus [2]. Joint frequency–phase modulation (JFPM) encodes dozens of targets within a narrow frequency band and has made SSVEP spellers with 40 or more commands a standard testbed for high-speed BCIs [3, 4]. Because the ITR increases with the accuracy of each selection and decreases with its duration, high-speed operation depends on accurate decoding at short data lengths.

Existing SSVEP decoding methods can be categorized into calibration-based and training-free methods. Calibration-based methods, such as task-related component analysis (TRCA) [5], multi-stimulus ensemble TRCA (ms-eTRCA) [6] and task-discriminant component analysis (TDCA) [7], learn spatial filters and templates from labeled trials of the user. They achieve the highest performance, with online ITRs above 300 bits/min [5], but require a calibration session in which the user gazes at every target several times. This session is time-consuming and fatiguing, its duration increases with the number of targets, and it must be repeated for new users and new stimuli [8, 9]. Training-free methods, such as canonical correlation analysis (CCA) [10] and filter-bank CCA (FBCCA) [11], match the EEG with sine–cosine reference signals and enable real-time decoding without previously recorded data from the user, but their accuracy deteriorates at short data lengths [11, 12]. Maintaining accuracy at short data lengths without calibration therefore remains a central challenge, which existing studies have addressed mainly through transfer learning and unsupervised online adaptation.

Transfer learning compensates for missing calibration data with data from other subjects or other stimuli. *Cross-subject transfer* regards existing users as the source domain and the new user as the target domain. Representative approaches transfer templates [12], spatial filters [13, 14] or impulse responses shared across subjects [15, 16], or train deep networks on many source subjects [17–19]. Some studies further adapt the networks to the new user with unlabeled data, either offline, which requires a batch of unlabeled trials to be accumulated beforehand [20, 21], or online through test-time adaptation, which updates the network trial by trial during use [22]. None of these methods requires labeled data from the new user, but their templates, spatial filters or output units are learned separately for each stimulus in the source data, so frequencies absent from these data cannot be recognized. *Cross-stimulus transfer* instead exploits the regularity of the SSVEP across stimulus frequencies. Since an SSVEP can be explained as the temporal superposition of transient responses [23], transfer learning based on CCA (tlCCA) [8] and the common impulse response method [24] estimate an impulse response at some frequencies and generate templates for others. Among deep networks, SRRNet [9] learns a regression from sine–cosine references to SSVEP templates, and generalized zero-shot learning networks [25, 26] embed stimulus signals and EEG in a common latent space. These methods can recognize unseen frequencies, but they are learned from labeled trials of the same user and shorten calibration without eliminating it. Cross-subject transfer therefore accommodates new users and cross-stimulus transfer accommodates new frequencies, but neither accommodates both without calibration.

*Unsupervised online adaptation* learns from the user’s own unlabeled trials during use. Online adaptive CCA (OACCA) is initialized with CCA and updates its spatial filters with the pseudo-labels of past trials [27]. Later studies introduced spatiotemporal equalization [28], reliability-based cleaning of pseudo-labels with adaptive templates (OAECA) [29], and a unified online framework for multi-stimulus CCA, TRCA and TDCA [30]. Because sine–cosine references exist for any frequency, these methods accommodate both new users and new frequencies. However, their initial pseudo-labels are derived from CCA. At short data lengths most of these labels are incorrect, so the initial adaptation is slow and can reinforce its own errors. These methods also use no information from previous users, although such data are usually available. The two lines of research are thus complementary. Cross-subject transfer provides population knowledge but is restricted to the source stimuli, whereas online adaptation is free of this restriction but lacks population knowledge.

Fig. 1a,b illustrates the limitations of the two lines. They are most pronounced when a new user operates a stimulus set containing frequencies absent from all previously recorded data. This scenario arises when a speller is extended with additional commands, when stimulus frequencies are reassigned to suit the refresh rate of another display, or when a system developed on one stimulus set is deployed with another. We term decoding in this scenario *doubly-unseen online* (DUO) decoding, in which the decoder can learn from the new user only through the unlabeled trials acquired during use. To our knowledge, this scenario has not been studied, and no protocol exists for evaluating it. A few methods combine population knowledge with adaptation to the new user, including online template transfer [12], online adaptation initialized with the models of representative users [31], per-trial fitting of transferred spatial filters [16] and test-time adaptation of pre-trained networks [22], but their templates or output units exist only for the stimuli present in the source data.

**Figure 1:**
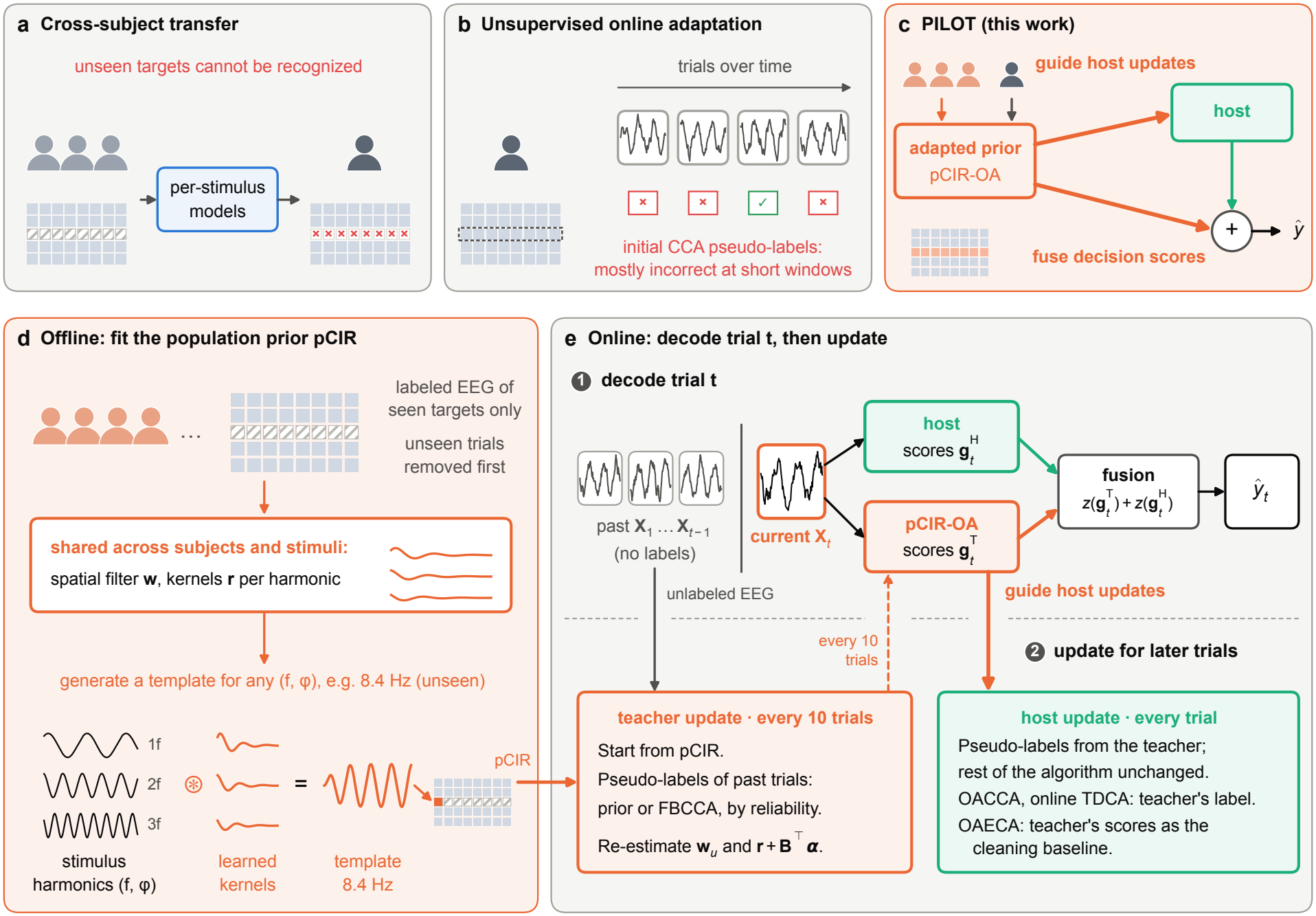
Overview of the PILOT framework. (a–c) Three ways to avoid calibrating a new user whose stimulus set contains targets that no source subject has seen. The grid is the 5 × 8 Benchmark layout; its third row, from 8.4 to 15.4 Hz, is unseen. The dark figure is the new user. (a) Cross-subject transfer learns templates, spatial filters or output units for each stimulus in the source data and has none for the unseen targets. (b) Unsupervised online adaptation accommodates any frequency, but its initial pseudo-labels are derived from CCA and are mostly incorrect at short windows. (c) PILOT fits a population prior that covers all targets, adapts it to the new user with unlabeled trials and integrates it into an existing host through two routes, by guiding the host’s updates and by fusing its scores with the host’s for each decision. (d) Offline, a spatial filter ***w*** and kernels ***r*** for each harmonic, shared across subjects and stimuli, are fitted on labeled EEG of source subjects at the seen targets (pCIR). Convolving the stimulus harmonics of any frequency *f* and phase *ϕ* with the learned kernels gives a template, shown here for the unseen target at 8.4 Hz. (e) Online, each trial is first decoded and then used for updating. ① The current trial ***X****_t_* is scored by the adapted prior (pCIR-OA) and by the host, and the decision fuses their standardized scores; until its first update, the teacher uses the population templates. ② After the decision, the host updates at every trial with the teacher as its source of pseudo-labels, and every ten trials the teacher is re-estimated on all past unlabeled trials, starting from pCIR. The models applied to trial *t* depend only on trials 1, …, *t −* 1; no label of the new user is used.

DUO decoding poses three difficulties. First, no user has provided data at the unseen frequencies, yet every decision is made among all targets, so decisions tend to be biased towards the seen targets. SRRNet generates templates for unseen classes, and its authors still reported this bias, especially when the ratio of seen to unseen classes was low [9]. Second, EEG responses differ between users [14], so population knowledge has to be adjusted to the new user, for whom no labeled trial is available. Third, the performance of online adaptation depends on the accuracy of its pseudo-labels, particularly during the initial trials [30], when the decoder has hardly any data from the new user. DUO decoding therefore requires a population prior that generates templates for seen and unseen targets with the same model, adapts to the new user from unlabeled trials and supplies pseudo-labels for online adaptation from the first trial.

To this end, we propose PILOT (Population-prior-Informed Labeling for Online Transfer), a plug-in framework that introduces a population stimulus prior into existing online adaptation methods, as outlined in Fig. 1c. In linear stimulus–response models, the impulse response is shared across stimuli, so a model fitted on source subjects at the seen frequencies can predict the average SSVEP of new users at other frequencies and phases within the stimulated band. Exploiting this property, we construct the prior, termed the population common impulse response (pCIR), from a spatial filter and an impulse response shared across subjects and stimuli. Its online adaptive version, pCIR-OA, is adapted to the new user with unlabeled trials and integrated into an existing online adaptation method, the *host*, through two routes. As a *pseudo-label teacher*, it replaces CCA as the source of the host’s pseudo-labels; as a second scorer, it contributes to each decision through the fusion of its standardized scores with those of the host.

PILOT has three characteristics suited to DUO decoding. First, it requires no data from the new user before use, and its adaptation is initialized with population knowledge rather than with CCA alone. Second, decoding and adaptation proceed concurrently, with the unlabeled trials acquired during use continually updating both the prior and the host. Third, the rest of the host algorithm is unchanged, so the host is replaceable and the contributions of the two routes can be separated. We instantiated PILOT with three hosts, OACCA, OAECA and online TDCA, and evaluated it under a causal DUO protocol on five public datasets comprising 317 subjects.

The main contributions of this study are summarized as follows.

1. We present the first study of DUO decoding, in which neither the user nor part of the stimulus frequencies appears in the training data, and establish a causal protocol to compare training-free, cross-subject and online adaptive methods on five public datasets. For simulated online evaluation with variable trial durations, we propose causal dynamic stopping (CDS), which excludes data recorded after each decision from adaptation.
2. We develop pCIR, a population stimulus prior shared across both subjects and stimuli, which generates templates for a new user at unseen frequencies within the seen band. Its online version, pCIR-OA, adapts to the user with unlabeled trials through a user-specific spatial filter and a low-rank kernel offset.
3. We propose PILOT, a plug-in framework that integrates the adapted prior into existing online methods as a pseudo-label teacher and a fused scorer. At 0.5 s, it raised the unseen-target accuracy of three hosts by 10.6 to 29.0 percentage points on the development datasets Benchmark and BETA and by 1.8 to 32.8 points on the external datasets UCSD, a wearable dataset and the older-adult dataset eldBETA, significantly in 14 of the 15 comparisons. The three PILOT variants were significantly more accurate than the existing methods in 174 of 180 comparisons, and the most accurate method on every dataset was one of them.
4. We characterize the operating range of PILOT and show that its short-window advantage translates into a higher communication rate. The gain is concentrated at short data lengths, is present from the first presentation of each target on the 40-target datasets and persists where the prior alone is less accurate than FBCCA. At 0.5 s, PILOT significantly raised the ITR of all three hosts on all five datasets, by 8.7 to 82.0 bits/min. Under CDS, it raised the ITR of the three hosts by 2.0 to 36.0 bits/min across the five datasets, with *p ≤* 0.020 in 14 of the 15 comparisons.

The remainder of this paper is organized as follows. Section 2 reviews related work. Section 3 presents the proposed method. Section 4 describes the experimental setup. Section 5 reports the results, Section 6 discusses the findings and limitations, and Section 7 concludes the paper.

## 2. Related work

We review the four lines of work introduced above, focusing on whether a method can score a stimulus frequency without training data and where its knowledge of the new user comes from. Table 1 summarizes the comparison.

**Table 1:** Requirements of representative methods. “Target labels”: labeled trials of the new user are needed. “Unseen *f*”: the method can score a stimulus frequency absent from all training data. “Source”: data of other subjects are used. “Online”: the model is updated during use.

| Family | Examples | Target labels | Unseen *f* | Source | Online |
|---|---|---|---|---|---|
| Training-free | CCA, MSI, MEC, FBCCA [10, 11, 32, 33] | no | yes | no | no |
| Cross-subject | tt-CCA, CSSFT, CIR, KnIFE [12, 14, 16, 18] | no | no | yes | no<sup>*a*</sup> |
| Cross-stimulus | tlCCA, SRRNet, GZSL [8, 9, 25] | yes | yes | no<sup>*b*</sup> | no |
| Online adaptation | OACCA, OAECA, online TDCA [27, 29, 30] | no | yes | no | yes |
| PILOT (this work) | pCIR-OA teacher + host | no | yes | yes | yes |

<sup>*a*</sup>Online tt-CCA [12], RCS [31] and test-time adaptation [22] update the model during use, but only for stimuli present in the source data. <sup>*b*</sup>One GZSL variant pre-trains on the data of all subjects [46].

### 2.1. Training-free recognition

CCA correlates the multichannel EEG with sine–cosine references at the stimulus frequency and its harmonics [10]. The minimum energy combination (MEC) [32] and the multivariate synchronization index (MSI) [33] use the same references with other detection statistics, and FBCCA combines CCA over several sub-bands to exploit higher harmonics [11]. These methods handle any frequency and need no data, but the references do not model the user’s response waveform or latency, and their accuracy is low for windows shorter than 1 s. JFPM [2], used in all datasets of this study, makes neighboring targets differ in phase as well as frequency. A sine–cosine reference without a latency model cannot fully use this difference; standard CCA needs an additional template-matching step to discriminate phases [34].

### 2.2. Cross-subject transfer

Transfer template CCA (tt-CCA) averages the trials of source subjects into templates for the new user, and its online variant (ott-CCA) updates these templates with trials for which the difference between the two largest correlations exceeds a threshold [12]. Prototype spatial filters capture the subspace shared by the CCA filters of several subjects [13], and cross-subject spatial filter transfer (CSSFT) transfers the model of an existing user with a strong SSVEP response [14]. Other methods model the SSVEP as the superposition of an impulse response shared across subjects [15, 16, 35]; the method of Xiong et al. additionally fits the spatial filters and template weights to each test trial [16]. Deep networks have been trained on source subjects for inter-subject classification [17], with domain generalization by knowledge distillation [18] and with contrastive learning [19]. They have also been adapted to the new user with unlabeled data, offline by source-free domain adaptation of a network pre-trained on source subjects [20, 36] or by dual-ensemble self-training (DEST) [21], and online by test-time adaptation [22]. All of these methods require no labeled trial of the new user. A related line reduces rather than removes calibration, aligning source data to a few labeled trials of the new user [37–40]. Transfer across datasets adds a timing mismatch between recordings, and the method of Jin et al. matches the transferred templates to the new user with a single 2-s labeled trial at 8 Hz [41]. In both lines, one template, filter or output unit is learned per stimulus present in the source data, so a frequency that no source subject saw cannot be scored.

### 2.3. Cross-stimulus transfer and stimulus–response models

SSVEPs can be explained as the temporal superposition of transient responses [23], so a linear model of the response to a stimulus sequence can predict responses to sequences that were never presented. For code-modulated VEPs, reconvolution is built on this superposition [42], and the linear model Code2EEG predicts the response to arbitrary stimulation patterns [43]. For transfer across SSVEP stimulus frequencies, tlCCA [8] and the common impulse response of Xiong et al. [24] are built on it as well. Other methods exploit different regularities across frequencies, namely common period repetition components [44] and source aliasing matrices shared by neighboring frequencies (msSAME) [45], or learn the relation between stimulus and response with deep networks. SRR-Net regresses sine–cosine references onto SSVEP templates [9], and generalized zero-shot learning (GZSL) networks embed stimulus signals and EEG in a common latent space [25, 26, 46]. These methods can recognize unseen frequencies but require labeled trials of the new user at the seen frequencies; one GZSL variant additionally pre-trains on the data of all subjects before fine-tuning on each user [46]. They therefore reduce, but do not remove, calibration. Our population prior, pCIR (Section 3.2), combines sharing across stimuli with sharing across subjects. The impulse response and the spatial filter of each sub-band are shared across stimuli, as in [24], and across subjects, as in [15, 16]. The cross-subject impulse-response methods above estimate a separate response for each stimulus, and the cross-stimulus methods are fitted to each user with labeled trials. To our knowledge, no previous calibration-free method shares the response across both; pCIR does, and thereby generates templates of unseen frequencies for a new user without calibration.

### 2.4. Unsupervised online adaptation

OACCA is initialized with CCA and, after each trial, updates a prototype spatial filter and an online multi-stimulus CCA (OMSCCA) model with the pseudo-labels of past trials [27]. STE-OACCA adds an online spatiotemporal equalization filter that suppresses background noise in the historical trials [28]. OAECA cleans pseudo-labels by comparing the reliability of the CCA baseline with that of the adapted model, and builds templates and global spatial filters from the cleaned trials [29]. A recent framework extends least-squares spatial filtering [47] to online multi-stimulus CCA, multi-stimulus TRCA and TDCA, and estimates a common impulse response from the user’s unlabeled data to generate templates for all stimuli [30]. In the code-modulated VEP literature, zero-training decoders learn from the user’s unlabeled data in the same spirit [48]. The performance of online adaptation depends on the accuracy of the pseudo-labels, especially during the initial trials [27, 30]. In these trials, the SSVEP methods above rely on CCA, whose labels are mostly incorrect at short windows, and they do not use the data of other users to improve them. Wang et al. identified the replacement of CCA in the initial trials by a model transferred from other domains as a future direction [30]; for unseen frequencies, such a model must generate templates for stimuli absent from the source data.

Other studies have combined online adaptation with the data of source subjects. Representative-based cold start (RCS) decodes up to the first 20 trials with FBCCA while selecting the most transferable source subjects without labels, and then adapts a TRCA model trained on their data with the pseudo-labeled trials of the new user [31]. The multi-stimulus least-squares transformation with online adaptation (ms-LST-OA) aligns source data to a few labeled trials of the new user before adapting online [49]. Both learn one template per target and therefore require source data recorded at every target; in addition, RCS still relies on FBCCA in its first trials, and ms-LST-OA requires calibration. For event-related potentials (ERPs), Kindermans et al. combined transfer from other users, unsupervised adaptation, a language model and dynamic stopping in a speller without calibration [50]; its decoder separates only target from non-target responses, so no stimulus is unseen. EDAPT pre-trains a deep decoder on many users and fine-tunes it during use, but the fine-tuning requires the labels of the new user’s trials [51]. None of these methods can therefore use other users’ data to supply pseudo-labels at frequencies the source subjects did not see. PILOT removes this limitation with a population prior that generates templates for such frequencies and supplies pseudo-labels from the first trial.

In KnIFE [18], CSCLN-DDTE [19] and DEST [21], a *teacher* network guides a student network during training; here the teacher supplies pseudo-labels online to another adaptation method. The online adaptation of the teacher, pCIR-OA, draws on two of the methods above. As in [30], an impulse response is estimated from the pseudo-labeled trials of the user; as in OAECA [29], the pseudo-label of each trial is chosen between two sources by reliability, a criterion related to the confidence-based selection of pseudo-labeled trials in cross-subject motor imagery [52]. pCIR-OA differs in two respects. Its estimation starts from the population parameters and restricts the kernel offset to a low-rank subspace learned from source subjects, and its two label sources are the population-based model and FBCCA rather than CCA and a model learned from the user alone.

## 3. Proposed method

Fig. 1d,e shows the offline and online stages of PILOT. Offline, a population prior is fitted on source subjects at seen frequencies (Section 3.2). Online, the prior is adapted to the new user from unlabeled trials (Section 3.3) and passed to a host method (Section 3.4). The components are named in three layers. pCIR is the offline population prior; pCIR-OA is pCIR with online adaptation and serves as the teacher; and PILOT is the complete framework, which fits the prior, adapts it online and attaches the resulting teacher to a host by replacing the host’s pseudo-labels and fusing the two score vectors. PILOT applied to a host X is denoted PILOT-X.

### 3.1. Problem formulation

DUO decoding is defined on a stimulus set of *N_f_* targets, in which target *c* flickers at frequency *f_c_* with initial phase *ϕ_c_*. The targets are divided into seen targets *C*_s_ and unseen targets *C*_u_. Labeled EEG is available from source subjects, but only for the seen targets. A new user, absent from the source data, then uses the full stimulus set. Each trial ***X****_t_* is decoded as soon as it ends, and the decoder may use the trials ***X***_1_, …, ***X****_t_*_−1_ of the same user but none of their labels. The decision is always taken among all *N_f_* targets, and the main measure is the accuracy on trials whose true target is in *C*_u_.

After preprocessing, a trial is ***X*** *∈* R*^K^*^×^*^C^*^×^*^T^* with *K* sub-bands of a filter bank, *C* channels and *T* samples starting at stimulus onset plus a fixed visual latency (Section 4.1). ***X****_k_ ∈* R*^C^*^×^*^T^* denotes sub-band *k*.

### 3.2. Population stimulus prior

The population prior has to generate templates for targets without any training data, so none of its parameters may be tied to a particular target. We use a linear stimulus–response model, in which a template depends on its target only through frequency and phase, and the spatial filter and kernels are fitted jointly on all source subjects and seen targets.

#### Template generator

For target *c*, harmonic *h* = 1, …, *H* and *q ∈ {*sin, cos*}*, let *u_c,h,q_*(*τ*) = *q*(2*πhf_c_τ* + *hϕ_c_*) be the stimulus regressor at time *τ* after stimulus onset. Following the superposition model of the SSVEP [23, 24], the template of sub-band *k* is a sum of convolutions,

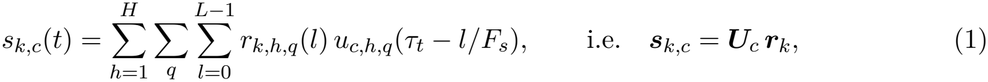

where *τ_t_* is the time of sample *t*, *F_s_* the sampling rate, ***r****_k_ ∈* R^2^*^HL^* stacks the kernels of all harmonics and ***U****_c_ ∈* R*^T^* ^×2^*^HL^* is the corresponding Toeplitz design matrix. In contrast to [24], which scales a single impulse response to the stimulus period, each harmonic has its own kernel of fixed duration. Because the regressors exist for any (*f, ϕ*), Eq. (1) generates templates for unseen targets. We use *H* = 5 harmonics and a kernel of *L* = 90 samples, or 360 ms; regressors before stimulus onset continue the steady-state sinusoid (Supplementary Section S4).

#### Score

With a spatial filter ***w****_k_ ∈* R*^C^* per sub-band, the score of target *c* is

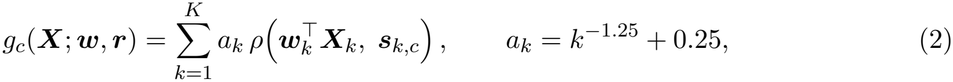

where *ρ* is the Pearson correlation and *a_k_* are the sub-band weights of FBCCA with their original constants; they decrease with *k* because the signal-to-noise ratio of the SSVEP harmonics decreases with frequency [11]. The prediction is arg max*_c_ g_c_*.

#### Fitting

Let 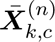 be the average over blocks of source subject *n ∈ S* for seen target *c ∈ C*_s_. For each sub-band, ***w****_k_* and ***r****_k_* are fitted to the objective

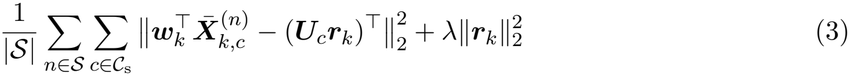

by alternating least squares [24]. With ***w****_k_* fixed, ***r****_k_* is a ridge regression; with ***r****_k_* fixed, ***w****_k_* is the least-squares solution with a ridge of 10^−6^ times the mean channel variance for numerical stability, which we rescale to unit norm to remove the scale ambiguity between ***w****_k_* and ***r****_k_*. We start from a filter that selects channel Oz, run 30 iterations and set *λ* to 10^−3^ times the mean diagonal of 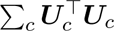. No data of unseen targets enter Eq. (3).

#### Low-rank kernel basis

Users differ in the shape of their response. To give the online adaptation a small number of meaningful directions, we refit the kernel of each source subject *n* with the shared ***w****_k_* fixed, giving ***r****_k_*^(^*^n^*^)^. We then take the first *D* = 3 right singular vectors of the matrix of deviations 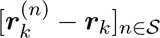 as the rows of ***B****_k_ ∈* R*^D^*^×2^*^HL^*. A user kernel is then 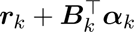 with ***α****_k_ ∈* R*^D^*.

### 3.3. Unsupervised online adaptation of the prior

pCIR describes the average response of the source subjects, from which the new user differs in spatial distribution and response waveform. We therefore estimate a spatial filter and a kernel offset for the new user from unlabeled trials. Every *E* trials, they are re-estimated from all past trials of the user. Each re-estimation starts from the population parameters (***w***, ***r***) and assigns new pseudo-labels to all past trials, so early incorrect labels can be corrected later. It runs five rounds of the following steps.

1. *Pseudo-labels.* Each past trial ***X****_j_* receives the label arg max*_c_ g_c_*(***X****_j_*) of the current model. Following OAECA [29], which chooses each pseudo-label between CCA and its adapted model by reliability, the label is replaced by the FBCCA label when the FBCCA scores of that trial have the higher reliability. The reliability of a score vector ***g*** is

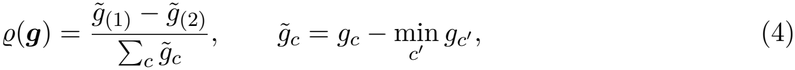

with *g̃*_(1)_ and *g̃*_(2)_ the largest and second-largest values. OAECA computes this measure on normalized scores without specifying the normalization; we subtract the minimum.
2. *Class means.* The past trials are averaged per pseudo-label, giving *X̅_k,c_* for every target that has received at least one trial.
3. *Spatial filter.* With the kernel fixed, ***w****_k_* is updated by the least-squares step of Eq. (3) on the user’s class means.
4. *Kernel offset.* With ***w****_k_* fixed, ***α****_k_* minimizes 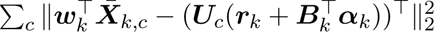.

The next *E* trials are scored with the adapted model by Eq. (2). The re-estimation runs between two trials and does not delay any decision (Section 5.9). A smaller *E* updates the prior more often at a higher computational cost; we use *E* = 10 and analyze the sensitivity to *E*, the rank *D* and the kernel length *L* in Section 5.8. The adaptation uses only the user’s unlabeled trials and their FBCCA scores, and it can refine the templates of unseen targets because they share the kernel with seen ones.

### 3.4. Teacher-guided host adaptation and score fusion

At trial *t*, the teacher pCIR-OA, whose parameters were estimated from the trials before *t*, scores ***X****_t_* and supplies a score vector ***g****_t_^T^* and a label 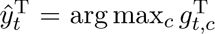. These outputs guide the adaptation of the host, which from the first trial learns from pseudo-labels that carry population knowledge, at seen and unseen frequencies alike. They enter the three hosts as follows.

#### OACCA

OACCA scores a trial by the sum of three correlations, namely those of CCA, a prototype spatial filter (PSF) learned from the CCA filters of past trials, and OMSCCA learned from past trials [27]. In the authors’ implementation, OMSCCA learns from the label predicted by CCA plus PSF, and a trial contributes to the PSF only when the CCA and final predictions agree. With the teacher, OMSCCA learns from *ŷ_t_^T^*, and a trial contributes the CCA filter of class *ŷ_t_^T^* to the PSF when *ŷ_t_^T^* agrees with the host’s final prediction. We call this host OACCA+T.

#### OAECA

OAECA cleans each pseudo-label by comparing the CCA baseline with the adapted model through the reliability of Eq. (4), and learns templates and spatial filters from the cleaned labels [29]. With the teacher, ***g****_t_^T^* replaces the CCA baseline in both the cleaning step and the score of the first trial. We call this host OAECA+T.

#### Online TDCA

Online TDCA updates its spatial filters and templates after every trial with the label it predicts itself [30]. With the teacher, it updates with *ŷ_t_^T^* instead. We call this host OTDCA+T.

##### Algorithm 1 PILOT for one new user. Every model applied to trial *t* depends only on the unlabeled trials ***X***_1_, …, ***X****_t_*_−1_.

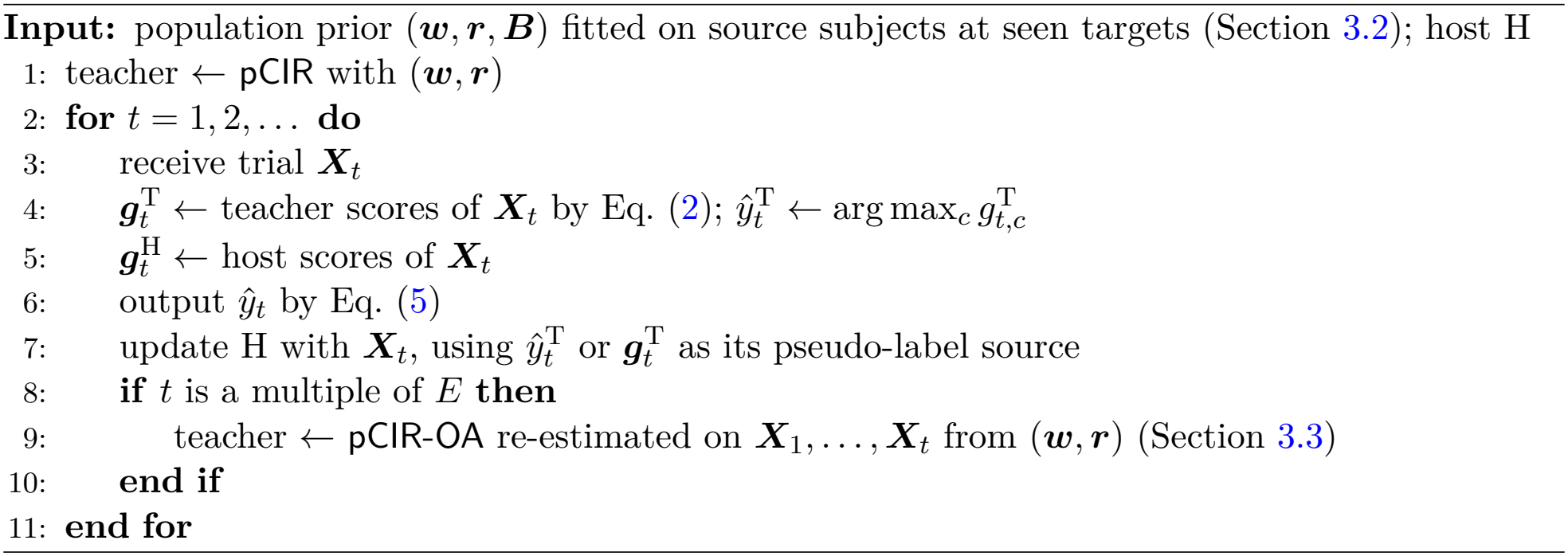

#### Score fusion

Teacher and host make partly different errors, so both contribute to each decision. Summing the scores of two decoders is established in SSVEP recognition [31, 49]; we first standardize each score vector so that teacher and host are on the same scale. The fused decision is

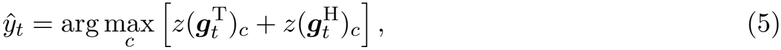

where ***g****_t_^H^* is the host’s score vector and *z* standardizes a vector across targets. Label replacement changes what the host learns, whereas fusion changes only the decision; Section 5.3 separates their contributions. The full PILOT uses both routes, and the variants without fusion serve as ablations. Nothing else in the hosts is changed. In particular, the hosts still update after every trial while the teacher updates every ten trials, and all hyperparameters keep the values of the original papers, except the number of neighboring frequencies of OAECA-M on the smaller stimulus sets (Supplementary Section S2). Algorithm 1 summarizes the online procedure for one new user.

## 4. Experimental setup

### 4.1. Datasets and preprocessing

We used five public datasets with 317 subjects in total. They cover 9 to 40 targets, stimulus frequencies from 8.0 to 15.8 Hz, laboratory and wearable recording devices, and older users; their characteristics are listed in Table 2. Benchmark [3] and BETA [4] share the same 40 JFPM targets, with frequencies from 8.0 to 15.8 Hz in steps of 0.2 Hz and phase steps of 0.5*π*; BETA was recorded outside a shielded room and has fewer blocks. The UCSD dataset [34] and the wearable dataset [53] share 12 targets from 9.25 to 14.75 Hz in steps of 0.5 Hz with phase steps of 0.5*π*. The wearable dataset recorded every subject with wet and dry electrodes; we used the wet recordings. Supplementary Sections S1 and S8 describe how the electrode index was determined and report the results on the dry recordings. eldBETA [54] was recorded in a shielded room from 100 older adults with a mean age of 63 years; its nine JFPM targets range from 8.0 to 12.0 Hz in steps of 0.5 Hz with phase steps of 0.5*π*.

**Table 2:** Datasets, subject splits and unseen targets.

| Dataset | Subjects | Targets | Blocks | Channels | Subject split | Unseen targets (Hz) |
|---|---|---|---|---|---|---|
| Benchmark [3] | 35 | 40 | 6 | 9 | 10-fold | 8.4, 9.4, ..., 15.4 (8) |
| BETA [4] | 70 | 40 | 4 | 9 | 10-fold | 8.4, 9.4, ..., 15.4 (8) |
| UCSD [34] | 10 | 12 | 15 | 8 | leave-one-out | 9.75, 11.25, 12.75, 14.25 (4) |
| Wearable [53] | 102 | 12 | 10 | 8 | 10-fold | 9.75, 11.25, 12.75, 14.25 (4) |
| eldBETA [54] | 100 | 9 | 7 | 9 | 10-fold | 8.5, 10.0, 11.5 (3) |

All trials were preprocessed in the same way. The window started at stimulus onset plus a visual latency of 0.14 s, or 0.135 s for UCSD following [34]. Each channel was demeaned, notch-filtered at the power-line frequency of 50 Hz, or 60 Hz for UCSD, band-pass filtered at 7–90 Hz and split into *K* = 5 Chebyshev type I sub-bands with lower pass-band edges of 6, 14, 22, 30 and 38 Hz; all filters were applied forward and backward to avoid phase shifts. UCSD data were resampled from 256 to 250 Hz, separately for each window and from the samples up to its end only, so that no window contained later data. For Benchmark, BETA and eldBETA we used nine parieto-occipital channels, Pz, PO5, PO3, POz, PO4, PO6, O1, Oz and O2; UCSD and the wearable dataset provide eight channels, all of which were used. The main window length was 0.5 s; we also report 0.3, 0.7 and 1.0 s.

### 4.2. DUO evaluation protocol

#### Subjects and targets

Subjects were split into folds (Table 2); each subject was a test subject exactly once, and the remaining subjects of the same dataset were the source subjects. For the 40-target datasets the unseen targets were the eight targets 8.4, 9.4, …, 15.4 Hz, i.e., the Grid distribution of unseen classes defined in [25] and adopted in [9]; they cover all four initial phases. For the 12- and 9-target datasets every third target in order of frequency was unseen. In each dataset, the unseen targets were spread over the stimulated band with seen targets on both sides, which corresponds to adding commands within an existing band. Trials of unseen targets were removed from all source data before any fitting, including the low-rank kernel basis. No data of a test subject, labeled or unlabeled, were used to fit the prior, to normalize data or to select hyperparameters; online, the methods learned only from the test subject’s earlier unlabeled trials.

#### Online presentation

The trials of a test subject were presented block by block in the recorded order, and in random order within each block. Each trial was decoded before it was added to the method’s history. Because the results of online adaptation depend on the order of presentation, we repeated the stream with ten random within-block orders and averaged the accuracy of each subject over the ten orders.

#### Measures

The primary measure was the accuracy on unseen-target trials, with the decision always taken among all 40, 12 or 9 targets. We also report the accuracy on all trials and the ITR in bits/min,

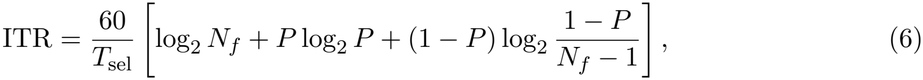

where *N_f_* is the number of targets, *P* the all-target accuracy of the subject and *T*_sel_ the selection time in seconds, i.e., the window length plus 0.5 s for gaze shifting; the ITR was set to zero when *P* was below chance. Accuracy was computed within each subject and then averaged across subjects. Methods were compared with the paired two-sided Wilcoxon signed-rank test across subjects. The significance stars in the tables are Holm-corrected within each dataset; unless stated otherwise, the *p*-values given in the text and tables are not corrected for multiple comparisons.

#### Development and external datasets

Benchmark and BETA are widely used as benchmark datasets for SSVEP decoding, and PILOT was developed on them. To avoid conclusions that hold only for these two datasets, we applied PILOT with the same settings and without further tuning to three external datasets, UCSD, the wearable dataset and eldBETA, which differ from the development datasets in the recording device, the stimulus set or the age of the subjects.

#### Causal dynamic stopping

Dynamic stopping, which terminates a trial as soon as the decision is sufficiently reliable, is an established strategy for increasing the communication rate of BCIs [55] and has been combined with unsupervised adaptation in ERP and code-modulated VEP spellers [48, 50]. To evaluate this combination on recorded SSVEP data, we propose *causal dynamic stopping* (CDS), a procedure for simulated online evaluation in which the stopping time of a trial determines both when the trial is decided and which of its data are available for subsequent adaptation. The same stopping rule was applied to PILOT and the existing methods. Each trial had a checkpoint every 0.1 s from 0.3 to 1.0 s. At each checkpoint, the method scored the data recorded up to that time, preprocessed separately for each checkpoint, and the scores were converted into the reliability of Eq. (4). The trial was decided as soon as the reliability reached a threshold *θ*; otherwise it continued to the next checkpoint, with a decision at 1.0 s at the latest.

In online use, no data are acquired after a trial has stopped. The trials of public datasets, however, have a fixed duration, so an unrestricted replay would update the models with data that would not exist online. In CDS, each checkpoint has its own online model for the corresponding window length, which is updated only with trials that lasted at least until that checkpoint. For example, a trial that stopped at 0.6 s updated the models of 0.3 to 0.6 s but not those of 0.7 to 1.0 s. No model thus learns from data recorded after a decision.

The selection time of a trial was its stopping time plus 0.5 s, and the ITR was computed by Eq. (6) from the all-target accuracy and the mean selection time of each subject. The threshold of each method was chosen from eight log-spaced values between 10^−3^ and 0.3 to maximize the mean ITR on the seen-target trials of a paired dataset; maximizing the ITR over all targets gave the same thresholds. Paired datasets share the same stimulus set, with Benchmark paired with BETA and UCSD with the wearable dataset. No other dataset shares the stimulus set of eldBETA, so its thresholds were selected on the wearable dataset, which has the same frequency spacing of 0.5 Hz and a similar number of targets. The threshold thus used no data of the evaluated dataset. CDS was applied to FBCCA, pCIR, the three hosts and the three PILOT variants on all five datasets.

### 4.3. Baselines and implementation details

#### Baselines

PILOT was compared with three categories of methods that require no calibration. The training-free methods were CCA [10], MSI [33], MEC [32] and FBCCA [11]. The cross-subject methods were tt-CCA and its online version ott-CCA [12], and CSSFT [14]. The online adaptive methods were OACCA [27], OAECA-M [29], and online msCCA, msTRCA and TDCA [30]; OAECA-M is the version of OAECA that cleans the pseudo-labels by model reliability and does not require error-related potentials. OACCA and online msCCA, msTRCA and TDCA were translated into Python from the authors’ MATLAB code, and the other methods were implemented from the descriptions in the original papers, with the parameters given there. Supplementary Section S2 lists the parameters and compares our implementations of the online adaptive methods with the results reported in the original papers. All baselines received the same preprocessed trials and the same presentation orders as PILOT.

The cross-subject methods have templates or spatial filters only for the seen targets. For unseen targets, tt-CCA and CSSFT therefore retained only the terms that do not depend on source data, namely those of CCA and FBCCA, and ott-CCA obtained a template only after the target was first predicted.

Three other types of calibration-free methods are not applicable to this protocol. The output units of cross-subject deep networks [17–19] correspond to the targets in the source data, so these networks cannot output unseen targets. RCS shortens its window after each batch of 20 trials [31] and does not operate at a fixed window length. STE-OACCA requires resting EEG recorded continuously before the test trial [28], whereas all datasets except eldBETA are released as segmented trials.

#### Proposed methods

We evaluate the zero-calibration prior, pCIR (Section 3.2); the teacher alone, pCIR-OA (Section 3.3); the three hosts with the teacher but without fusion, OACCA+T, OAECA+T and OTDCA+T; and the full PILOT, PILOT-OACCA, PILOT-OAECA and PILOT-OTDCA (Section 3.4). For each window length the prior was refitted on the source subjects of each fold. All methods were run on an Intel Core i7-13700KF CPU in Python 3.12.12 with NumPy 2.4.2 and SciPy 1.17.1.

## 5. Results and analysis

### 5.1. Comparison with existing methods

Table 3 compares the unseen-target accuracy of all methods at 0.5 s. The most accurate method on each of the five datasets was a PILOT variant. Comparing each of the three PILOT variants with each of the 12 existing methods on the five datasets gave 180 comparisons. PILOT was significantly more accurate in 174 of them, by 3.5 to 64.5 points, and significantly less accurate in only one, between PILOT-OAECA and OACCA on the wearable dataset. These tests were Holm-corrected within the 12 comparisons of each variant and dataset. Among the existing methods, online adaptive methods were the most accurate, with OAECA-M reaching 47.1%, 36.4% and 63.7% on Benchmark, BETA and eldBETA, and OACCA 34.2% and 53.3% on UCSD and the wearable dataset. Training-free methods do not learn from the user’s trials, and the best of them reached only 21.5 to 42.5% across the datasets. Cross-subject methods use the data of source subjects but were less accurate than FBCCA on every dataset (all *p <* 0.003).

**Table 3:** Unseen-target accuracy at a 0.5 s window, in %, mean *±* SD across subjects. The decision is among all 40 targets on Benchmark and BETA, all 12 on UCSD and Wearable and all 9 on eldBETA; chance is 2.5%, 8.3% and 11.1%. Each subject’s accuracy is first averaged over ten presentation orders. Bold: best per dataset. Asterisks mark a difference from the same host without the teacher, namely OACCA, OAECA-M or online TDCA, by a paired two-sided Wilcoxon signed-rank test with Holm correction over the six comparisons per dataset: *^∗^p <* 0.05, *^∗∗^p <* 0.01, *^∗∗∗^p* < 0.001.

| Method | Benchmark | BETA | UCSD | Wearable (wet) | eldBETA |
|  | *n* = 35 | *n* = 70 | *n* = 10 | *n* = 102 | *n* = 100 |
|---|---|---|---|---|---|
| *Training-free* |  |  |  |  |  |
| CCA | 16.5 ± 12.2 | 16.8 ± 11.7 | 20.7 ± 9.4 | 38.1 ± 21.2 | 37.8 ± 20.9 |
| MSI | 13.4 ± 8.0 | 15.0 ± 10.1 | 22.3 ± 7.5 | 37.3 ± 18.4 | 35.0 ± 19.1 |
| MEC | 8.3 ± 6.2 | 8.9 ± 8.1 | 15.5 ± 8.1 | 26.3 ± 17.7 | 27.2 ± 14.7 |
| FBCCA | 21.5 ± 11.9 | 23.3 ± 15.0 | 20.3 ± 8.7 | 42.0 ± 23.3 | 42.5 ± 21.9 |
| *Cross-subject* |  |  |  |  |  |
| tt-CCA (extended) | 0.0 ± 0.0 | 0.0 ± 0.0 | 1.8 ± 1.5 | 8.9 ± 9.0 | 3.8 ± 4.7 |
| ott-CCA (extended) | 0.0 ± 0.0 | 0.0 ± 0.0 | 2.0 ± 2.3 | 21.6 ± 17.6 | 9.5 ± 11.6 |
| CSSFT (extended) | 18.3 ± 12.0 | 20.5 ± 14.1 | 8.0 ± 5.6 | 28.7 ± 21.3 | 21.8 ± 16.3 |
| *Online adaptation* |  |  |  |  |  |
| OACCA | 42.8 ± 28.7 | 29.7 ± 21.1 | 34.2 ± 20.8 | 53.3 ± 30.1 | 60.8 ± 28.9 |
| OAECA-M | 47.1 ± 29.8 | 36.4 ± 23.6 | 32.3 ± 21.1 | 43.3 ± 32.0 | 63.7 ± 29.1 |
| online msCCA | 26.4 ± 18.8 | 20.3 ± 13.7 | 25.4 ± 19.6 | 49.2 ± 30.3 | 59.1 ± 29.6 |
| online msTRCA | 27.0 ± 19.8 | 24.1 ± 16.8 | 26.8 ± 20.6 | 30.1 ± 23.7 | 59.0 ± 29.3 |
| online TDCA | 31.1 ± 23.6 | 26.4 ± 17.9 | 25.1 ± 15.7 | 46.6 ± 29.3 | 58.1 ± 28.3 |
| *Ours* |  |  |  |  |  |
| pCIR | 32.3 ± 22.4 | 25.8 ± 16.9 | 42.3 ± 21.7 | 28.1 ± 15.0 | 36.4 ± 21.4 |
| pCIR-OA | 51.3 ± 29.3 | 38.8 ± 23.6 | 49.6 ± 25.5 | 41.9 ± 23.6 | 56.7 ± 25.8 |
| OACCA+T | 54.6 ± 31.4<sup>***</sup> | 39.2 ± 22.8<sup>***</sup> | 58.6 ± 27.4<sup>*</sup> | 55.2 ± 29.3 | 65.0 ± 26.1<sup>*</sup> |
| PILOT-OACCA | 58.1 ± 31.9<sup>***</sup> | 45.2 ± 24.9<sup>***</sup> | 60.6 ± 30.1<sup>*</sup> | 55.1 ± 28.6 | 66.3 ± 26.1<sup>**</sup> |
| OAECA+T | 59.4 ± 32.7<sup>***</sup> | 46.5 ± 25.3<sup>***</sup> | 59.6 ± 29.3<sup>*</sup> | 43.5 ± 31.6 | 67.8 ± 25.4<sup>*</sup> |
| PILOT-OAECA | 59.7 ± 31.7<sup>***</sup> | 46.9 ± 25.4<sup>***</sup> | **60.9** ± 30.2<sup>\*</sup> | 47.2 ± 29.3<sup>**</sup> | **68.3** ± 25.3<sup>\*</sup> |
| OTDCA+T | 54.3 ± 29.9<sup>***</sup> | 42.0 ± 23.7<sup>***</sup> | 50.9 ± 25.9<sup>*</sup> | 56.0 ± 28.6<sup>***</sup> | 60.7 ± 26.3<sup>*</sup> |
| PILOT-OTDCA | **60.1** ± 30.7<sup>\*\*\*</sup> | **47.8** ± 24.7<sup>\*\*\*</sup> | 57.9 ± 28.4<sup>*</sup> | **56.8** ± 28.6<sup>\*\*\*</sup> | 65.7 ± 26.1<sup>***</sup> |

The low accuracy of the cross-subject methods arises because the transferred templates and spatial filters raise the scores of seen targets only, which biases the decisions toward seen targets. In tt-CCA, for example, the score of a seen target is the sum of one CCA coefficient and two correlations with its template, whereas an unseen target has no template and is scored by the CCA coefficient alone. An unseen target is selected only if its score exceeds that of every seen target, which becomes less likely as the number of seen targets increases. Benchmark and BETA have 32 seen targets, and in every unseen-target trial at least one of them scored higher than all unseen targets, so the accuracy of tt-CCA was zero. The accuracy of ott-CCA was also zero, because it builds a template for an unseen target only after the target has first been selected. The other three datasets have only six or eight seen targets, and tt-CCA and ott-CCA recognized 1.8 to 8.9% and 2.0 to 21.6% of their unseen-target trials. When the candidates of Benchmark and BETA were reduced to eight seen and four unseen targets, as on UCSD and the wearable dataset, the accuracy of tt-CCA rose to 2.6% and 2.3%; with all 40 candidates but source templates for every target, it rose to 24.8% and 19.0% (Supplementary Section S2).

PILOT raised the mean accuracy of all three hosts on all five datasets, and 14 of the 15 comparisons were significant after Holm correction (Table 3, Supplementary Section S3). On the development datasets Benchmark and BETA, PILOT-OACCA exceeded OACCA by 15.4 and 15.5 points, PILOT-OAECA exceeded OAECA-M by 12.6 and 10.6 points, and PILOT-OTDCA exceeded online TDCA by 29.0 and 21.4 points (all *p <* 0.001). The gain held on the external datasets, where the three hosts improved by 26.4 to 32.8 points on UCSD, 1.8 to 10.2 on the wearable dataset and 4.6 to 7.6 on eldBETA, which was recorded from older adults; only the 1.8 points of PILOT-OACCA on the wearable dataset were not significant (*p* = 0.13). Online TDCA was the host with the largest gain on every dataset. Fig. 2 plots the unseen-target accuracy of each subject. The gain was spread across subjects, with PILOT-OAECA improving 29 of 35 subjects on Benchmark, 53 of 70 on BETA, all 10 on UCSD, 61 of 102 on the wearable dataset and 62 of 100 on eldBETA.

**Figure 2:**
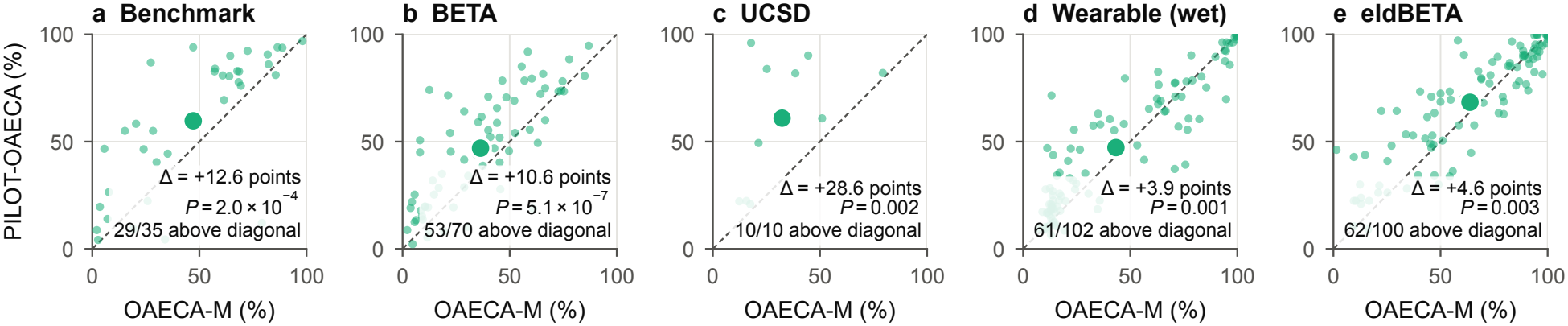
Per-subject unseen-target accuracy of OAECA-M and PILOT-OAECA at 0.5 s. PILOT-OAECA was more accurate than OAECA-M for most subjects on every dataset. Each point is one subject, averaged over ten presentation orders, with OAECA-M on the horizontal axis and PILOT-OAECA on the vertical axis; the large marker is the mean. Points above the dashed diagonal improved. Δ is the mean difference and *P* the paired two-sided Wilcoxon test. (a) Benchmark; (b) BETA; (c) UCSD; (d) Wearable (wet); (e) eldBETA.

PILOT also exceeded the most accurate existing method on each dataset. PILOT-OTDCA was 13.0, 11.4, 23.8 and 3.5 points more accurate than the best existing method on Benchmark, BETA, UCSD and the wearable dataset (*p* = 1.1 × 10^−4^, 4.0 × 10^−8^, 0.0020 and 0.0025) and 1.9 points more accurate on eldBETA (*p* = 0.13). The most accurate method on eldBETA was PILOT-OAECA, 4.6 points above OAECA-M (*p* = 0.0035). The accuracy of PILOT also depended on the host itself. On the wearable dataset, OAECA-M was 9.9 points less accurate than OACCA, and PILOT-OAECA, although more accurate than OAECA-M, remained 6.0 points below OACCA; with online TDCA as the host, PILOT reached 56.8%, the highest accuracy on this dataset.

Combining the prior with a host was more accurate than using either alone. On its own, the prior had an advantage that varied across datasets. The zero-calibration pCIR exceeded FBCCA by 10.8, 2.5 and 22.0 points on Benchmark, BETA and UCSD (*p* = 0.0035, 0.23 and 0.0039) but was 14.0 and 6.0 points less accurate on the wearable dataset and eldBETA (*p* = 4.4 × 10^−10^ and *p* = 0.012). With online adaptation, pCIR-OA exceeded OACCA by 8.6, 9.1 and 15.5 points on the first three datasets (*p* = 0.0078, 3.1 × 10^−6^ and 0.027) and was 11.3 and 4.0 points less accurate on the last two (*p* = 1.4 × 10^−9^ and *p* = 0.022); its advantage of 4.2 and 2.5 points over OAECA-M on Benchmark and BETA was not significant (*p* = 0.08 and *p* = 0.18). Integrated into a host, the three PILOT variants were 5.3 to 14.9 points more accurate than pCIR-OA on all five datasets (all *p <* 0.004), and their mean accuracy was also higher than that of their hosts. Even on the wearable dataset and eldBETA, where the prior alone was less accurate than FBCCA, five of the six gains of PILOT over its hosts were significant; Supplementary Section S4 further analyzes how the gain relates to the accuracy of the prior. The prior and the host are thus complementary, and the prior is more effective inside a host than as a stand-alone decoder. Section 5.2 analyzes the contribution of each component.

### 5.2. Ablation study

We removed the components of the teacher one at a time and measured the unseen-target accuracy of the teacher decoding alone, pCIR-OA, and of the full method, PILOT-OAECA, with the results given in Table 4. The population prior and online adaptation were the main sources of accuracy. Without the population prior, when the same alternating updates were started from FBCCA pseudo-labels, PILOT-OAECA lost 17.9 and 13.6 points on Benchmark and BETA and was 5.3 and 3.0 points less accurate than the host alone (*p* = 0.0092 and *p* = 0.0027). The gain of PILOT therefore comes from population knowledge and not from adding a second decoder to the host. Online adaptation fits the prior to the new user. Without it, when the zero-calibration pCIR served as the teacher, PILOT-OAECA lost 12.1 and 6.8 points and exceeded the host by only 0.5 and 3.8 points (*p* = 0.45 and *p* = 0.055). The effect of online adaptation on the teacher was also significant on the external datasets, where pCIR-OA exceeded pCIR by 7.3 points on UCSD, 13.9 on the wearable dataset and 20.3 on eldBETA (all *p <* 0.01).

**Table 4:**
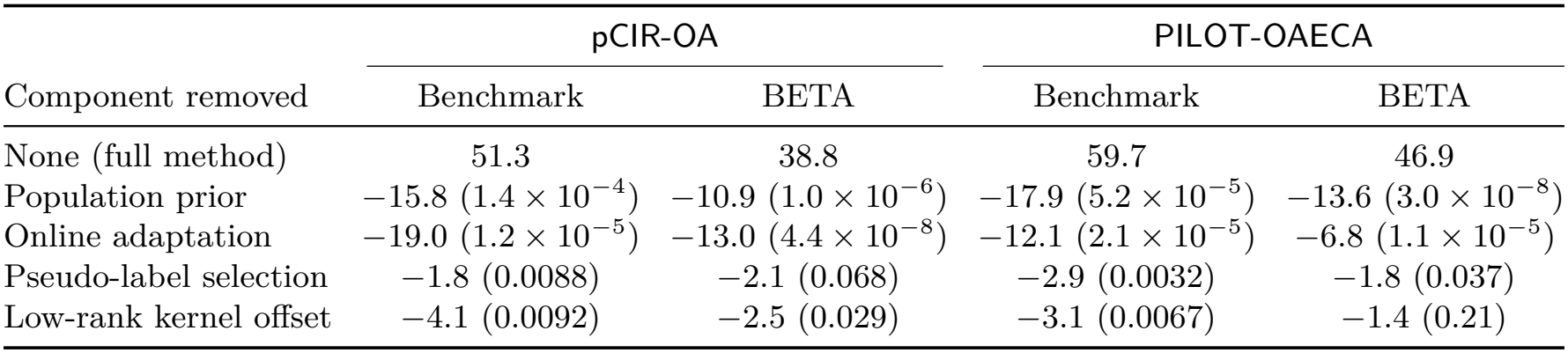
Ablation of the teacher. The first row gives the unseen-target accuracy of the full method in %; the other rows give the change in accuracy in percentage points when a component was removed, with the paired two-sided Wilcoxon *p* in parentheses. Window 0.5 s.

|  | pCIR-OA |  | PILOT-OAECA |  |
| Component removed | Benchmark | BETA | Benchmark | BETA |
|---|---|---|---|---|
| None (full method) | 51.3 | 38.8 | 59.7 | 46.9 |
| Population prior | −15.8 (1.4 × 10<sup>−4</sup>) | −10.9 (1.0 × 10<sup>−6</sup>) | −17.9 (5.2 × 10<sup>−5</sup>) | −13.6 (3.0 × 10<sup>−8</sup>) |
| Online adaptation | −19.0 (1.2 × 10<sup>−5</sup>) | −13.0 (4.4 × 10<sup>−8</sup>) | −12.1 (2.1 × 10<sup>−5</sup>) | −6.8 (1.1 × 10<sup>−5</sup>) |
| Pseudo-label selection | −1.8 (0.0088) | −2.1 (0.068) | −2.9 (0.0032) | −1.8 (0.037) |
| Low-rank kernel offset | −4.1 (0.0092) | −2.5 (0.029) | −3.1 (0.0067) | −1.4 (0.21) |

Two further design choices within the teacher also increased the accuracy. When only the pseudo-labels of the prior were used, without selection between the prior and FBCCA by reliability, PILOT-OAECA lost 2.9 and 1.8 points (*p* = 0.0032 and *p* = 0.037; Supplementary Section S4). The low-rank kernel offset fits the templates to the user’s response waveform; removing it lowered the accuracy of PILOT-OAECA by 3.1 and 1.4 points, the latter not significant (*p* = 0.21). With either of them removed, PILOT-OAECA was still 8.7 to 9.7 points more accurate than the host (all *p <* 0.003).

The prior did not require a more complex structure. On Benchmark, three components per sub-band, a multichannel generator with ensemble TRCA, and a generator with TDCA did not exceed the single-component prior and were 0.9 to 2.1 points less accurate. A per-trial latency search in the teacher raised PILOT-OAECA by at most 2.7 points on BETA and the wearable dataset (Supplementary Section S8).

### 5.3. Label replacement and score fusion

We applied the two routes of the prior separately and together in three hosts on five datasets, with the results given in Table 5. Label replacement and score fusion each raised the mean accuracy of the host, and their combination gave the largest gain. Of the 15 cases, the gain was significant in 13 for label replacement and in 14 for fusion, and the combination was the most accurate in 14. With online TDCA as the host, the effects of the two routes added up. The combination was 0.7 to 7.1 points more accurate than label replacement alone on all five datasets (all *p <* 0.05) and 2.7 to 7.9 points more accurate than fusion alone on every dataset except eldBETA (all *p <* 0.004).

**Table 5:** Effect of the two routes of the prior on three hosts at 0.5 s. The host column gives the unseen-target accuracy of the host alone, in %; the other three columns give the gain from label replacement, from fusion with the scores of pCIR-OA and from both, in percentage points, with the paired two-sided Wilcoxon *p* in parentheses. Both routes together constitute PILOT. Bold: largest of the three gains.

| Host | Dataset | Host alone | Label replacement | Score fusion | Both |
|---|---|---|---|---|---|
| OACCA | Benchmark | 42.8 | +11.8 (2.7 × 10<sup>−4</sup>) | +14.0 (1.1 × 10<sup>−5</sup>) | +**15.4** (1.5 × 10<sup>−4</sup>) |
|  | BETA | 29.7 | +9.5 (3.9 × 10<sup>−8</sup>) | +13.5 (2.2 × 10<sup>−11</sup>) | +**15.5** (3.9 × 10<sup>−10</sup>) |
|  | UCSD | 34.2 | +24.4 (0.0020) | +18.7 (0.0020) | +**26.4** (0.0020) |
|  | Wearable (wet) | 53.3 | +**1.9** (0.059) | +1.4 (0.094) | +1.8 (0.13) |
|  | eldBETA | 60.8 | +4.3 (0.0042) | +5.1 (1.8 × 10<sup>−6</sup>) | +**5.5** (7.3 × 10<sup>−4</sup>) |
| OAECA-M | Benchmark | 47.1 | +12.3 (1.3 × 10<sup>−4</sup>) | +10.9 (5.0 × 10<sup>−5</sup>) | +**12.6** (2.0 × 10<sup>−4</sup>) |
|  | BETA | 36.4 | +10.1 (4.5 × 10<sup>−7</sup>) | +9.8 (3.7 × 10<sup>−10</sup>) | +**10.6** (5.1 × 10<sup>−7</sup>) |
|  | UCSD | 32.3 | +27.3 (0.0020) | +17.7 (0.0039) | +**28.6** (0.0020) |
|  | Wearable (wet) | 43.3 | +0.1 (0.73) | +3.5 (7.6 × 10<sup>−6</sup>) | +**3.9** (0.0014) |
|  | eldBETA | 63.7 | +4.0 (0.021) | +3.0 (1.8 × 10<sup>−4</sup>) | +**4.6** (0.0035) |
| Online TDCA | Benchmark | 31.1 | +23.2 (4.5 × 10<sup>−6</sup>) | +25.2 (1.2 × 10<sup>−6</sup>) | +**29.0** (4.2 × 10<sup>−6</sup>) |
|  | BETA | 26.4 | +15.6 (2.0 × 10<sup>−11</sup>) | +18.7 (2.5 × 10<sup>−12</sup>) | +**21.4** (5.2 × 10<sup>−12</sup>) |
|  | UCSD | 25.1 | +25.7 (0.0020) | +24.9 (0.0020) | +**32.8** (0.0020) |
|  | Wearable (wet) | 46.6 | +9.4 (8.5 × 10<sup>−13</sup>) | +5.8 (2.2 × 10<sup>−10</sup>) | +**10.2** (1.8 × 10<sup>−11</sup>) |
|  | eldBETA | 58.1 | +2.6 (0.010) | +7.3 (1.8 × 10<sup>−9</sup>) | +**7.6** (1.4 × 10<sup>−6</sup>) |

The relative contribution of the two routes varied with the host and the dataset, and their combination made PILOT independent of either one. For OAECA on UCSD, label replacement was more effective, with a gain of 27.3 points against 17.7 for fusion; on the wearable dataset, label replacement added only 0.1 points (*p* = 0.73), whereas fusion added 3.5 points. The combination gained 28.6 and 3.9 points on these two datasets, more than the stronger single route in both cases. On Benchmark and BETA, the two routes largely overlapped for OAECA, and fusion added only 0.3 and 0.4 points to label replacement (*p* = 0.92 and *p* = 0.35), possibly because the cleaning step of OAECA already compares its own scores with those of the teacher.

The gain from label replacement arises from a more accurate learning signal. After each trial, a host updates its models with one pseudo-label, and the accuracy of these labels over the session is shown in Fig. 3. The teacher made the pseudo-labels significantly more accurate in 14 of the 15 comparisons across the three hosts and five datasets. On Benchmark, BETA and UCSD, the teacher raised the accuracy of the labels used by OMSCCA inside OACCA from 27.3%, 26.3% and 27.3% to 47.6%, 39.4% and 55.7%, and that of the cleaned labels of OAECA from 32.5%, 29.6% and 31.2% to 50.2%, 42.5% and 61.8%; those of online TDCA rose from 30.3%, 26.4% and 29.3% to 47.6%, 39.4% and 55.7% (all *p ≤* 0.002). On eldBETA, the labels of OACCA and OAECA improved by 10.4 and 7.0 points (*p <* 10^−6^), whereas the own labels of online TDCA were as accurate as those of the teacher, at 58.8% and 58.3% (*p* = 0.67). For all three hosts and on all five datasets, subjects whose labels improved more also gained more from label replacement (Spearman *ρ* = 0.61–0.95, all *p <* 0.003). When the hosts were supplied with labels of controlled accuracy, the accuracy of OACCA and OAECA likewise increased monotonically with that of the labels (Supplementary Section S4). On the wearable dataset, the labels of online TDCA rose from 44.2% to 51.7% (*p* = 6.3 × 10^−6^), and label replacement raised its accuracy by 9.4 points; the labels of OAECA rose only from 42.2% to 47.2%, and label replacement did not raise its accuracy.

**Figure 3:**
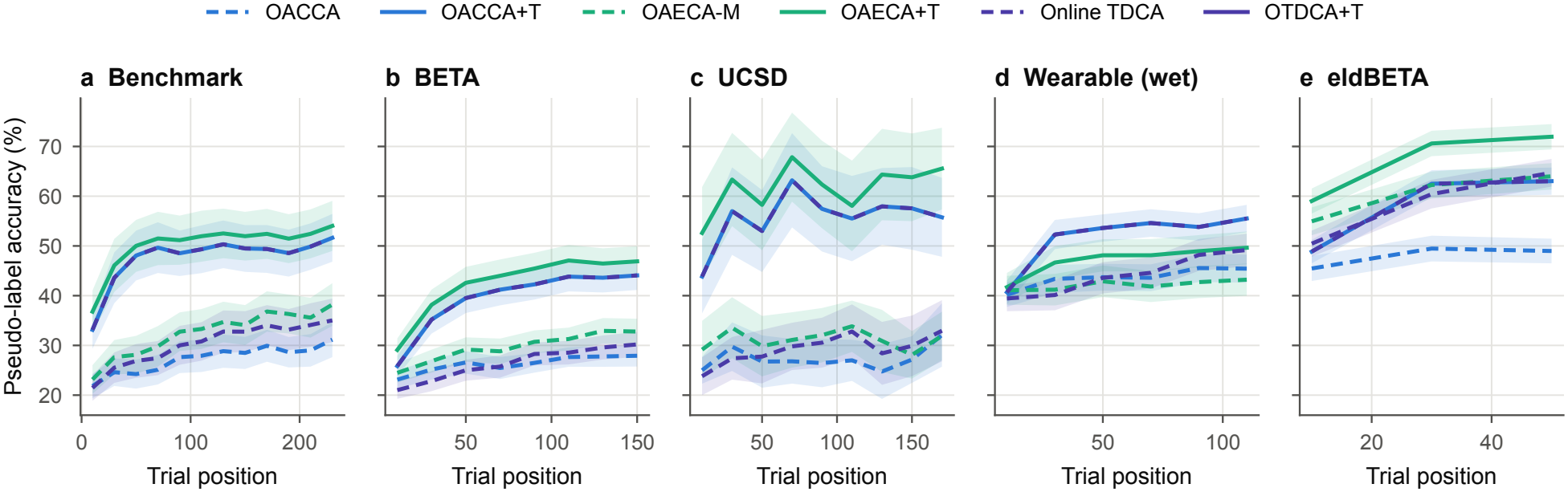
Accuracy of the pseudo-labels with which the hosts updated their models as a function of trial position at 0.5 s. Trials are numbered in the order of online presentation, and each point averages 20 consecutive trials of seen and unseen targets. The teacher made the labels that the hosts learned from more accurate. Dashed lines: hosts without the teacher; solid lines: hosts with the teacher. For OACCA, the labels are those used to update OMSCCA, namely the predictions of CCA plus PSF without the teacher and the predictions of the teacher with it. For OAECA, they are the cleaned labels, chosen between the predictions of CCA and the adaptive model without the teacher and between those of the teacher and the adaptive model with it. Online TDCA uses its own predictions without the teacher and those of the teacher with it, so the curves of OTDCA+T and OACCA+T coincide and are drawn in alternating blue and violet. Score fusion does not affect the updates, so PILOT uses the same labels as the corresponding solid line. The true targets are used only to compute the accuracy. Bands are *±*1 standard error of the mean (SEM) across subjects. (a) Benchmark, *n* = 35; (b) BETA, *n* = 70; (c) UCSD, *n* = 10; (d) Wearable (wet), *n* = 102; (e) eldBETA, *n* = 100.

### 5.4. Learning curves

Fig. 4 shows how the unseen-target accuracy developed over the session. PILOT raised the accuracy from the beginning of use and shortened the start-up phase of online adaptation. On the 40-target datasets, the first 40 trials are the first presentation of every target. The hosts rely on CCA in this phase and were close to FBCCA, with accuracies of 23.7% to 26.9% for the three hosts on Benchmark and 20.3% to 24.7% on BETA. With PILOT, they reached 47.7% to 48.2% and 34.7% to 36.9% (all *p <* 10^−4^). PILOT was therefore effective from the first selection of each unseen frequency. The advantage lasted until the end of the session. Over trials 81 to 240 on Benchmark and trials 81 to 160 on BETA, PILOT still raised the three hosts by 9.5 to 29.5 and by 9.2 to 23.4 points (all *p <* 0.003).

**Figure 4:**
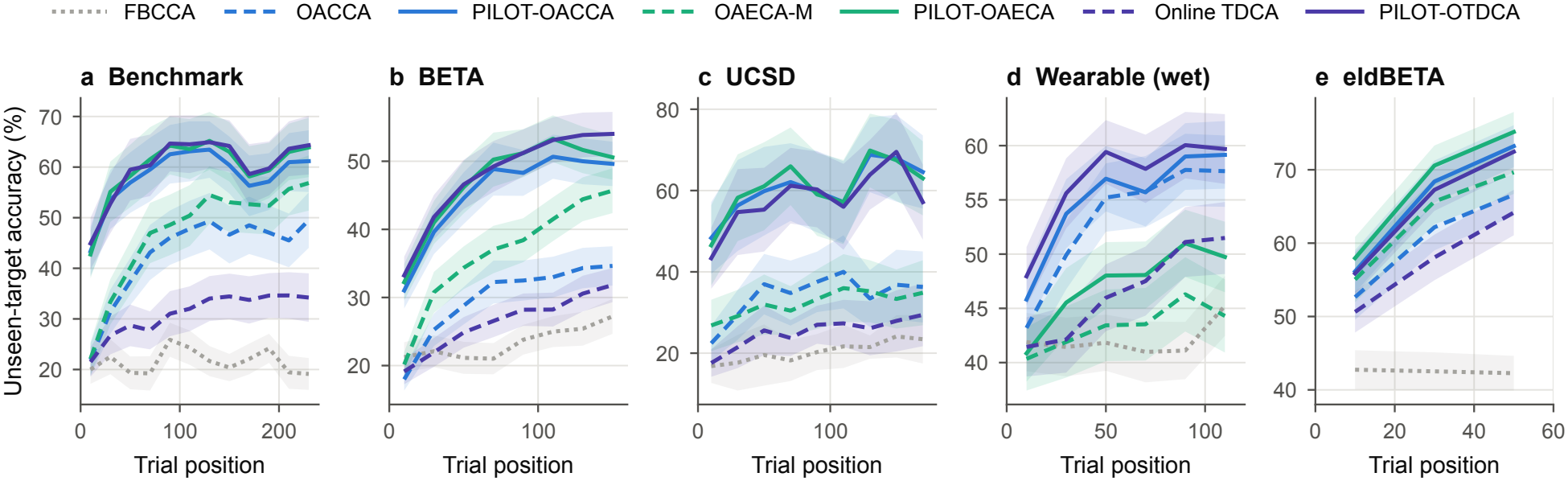
Unseen-target accuracy as a function of trial position at 0.5 s. Trials are numbered in the order of online presentation, and each point averages the unseen-target trials among 20 consecutive trials. PILOT shortened the start-up phase of online adaptation. Dashed lines: the three hosts; solid lines of the same color: the hosts with PILOT; dotted lines: FBCCA. Lines are means across subjects and bands are *±*1 SEM. (a) Benchmark, *n* = 35; (b) BETA, *n* = 70; (c) UCSD, *n* = 10; (d) Wearable (wet), *n* = 102; (e) eldBETA, *n* = 100, whose sessions have 63 trials.

The accuracy of PILOT also continued to increase during use. From the first to the last presentation of the targets, the unseen-target accuracy of the three PILOT variants rose by 13.4 to 15.7 points on Benchmark, 15.1 to 17.1 on BETA, 19.5 to 22.8 on UCSD, 11.6 to 15.3 on the wearable dataset and 24.1 to 25.0 on eldBETA (all *p ≤* 0.016). FBCCA, which does not adapt, changed by *−*1.8, +4.6, +12.5, +3.2 and +0.7 points over the same trials, significantly only on BETA (*p* = 0.021; *p ≥* 0.34 elsewhere), so the increase of PILOT stemmed mainly from its online adaptation.

On the three datasets with fewer targets, the first presentation ends after 9 or 12 trials, about when the teacher is first updated, and the advantage of PILOT appeared mainly afterwards. At the first presentation, the differences between PILOT and the three hosts were +17.8 to +23.0 points on UCSD, +1.9 to +3.0 on eldBETA and *−*0.2 to +5.6 on the wearable dataset, and three of the nine were significant. At later presentations, they were +26.7 to +33.5, +4.9 to +8.3 and +1.7 to +10.7 points, all significant (*p ≤* 0.002) except that of OACCA on the wearable dataset (*p* = 0.20).

### 5.5. Effect of window length

As shown in Fig. 5, the advantage of PILOT over the range from 0.3 to 1.0 s was concentrated at short windows; Supplementary Section S5 lists the values. At 0.3 s, the three hosts recognized only 7.2% to 8.7% of the unseen-target trials on Benchmark and 7.0% to 8.0% on BETA, whereas with PILOT they reached 31.8% to 32.8% and 20.3% to 22.9%. The gain was 16.2 to 21.5 points on UCSD and 13.3 to 16.9 on eldBETA (all *p ≤* 0.020), and 2.9 to 4.5 points on the wearable dataset, where it was not significant (*p ≥* 0.069). At 0.5 s, the three hosts gained 1.8 to 32.8 points across the five datasets, and 14 of the 15 comparisons were significant. At 0.7 s, the gain was still 3.8 to 18.0 points on Benchmark, 4.1 to 15.7 on BETA and 10.8 to 17.9 on UCSD (all *p ≤* 0.014).

**Figure 5:**
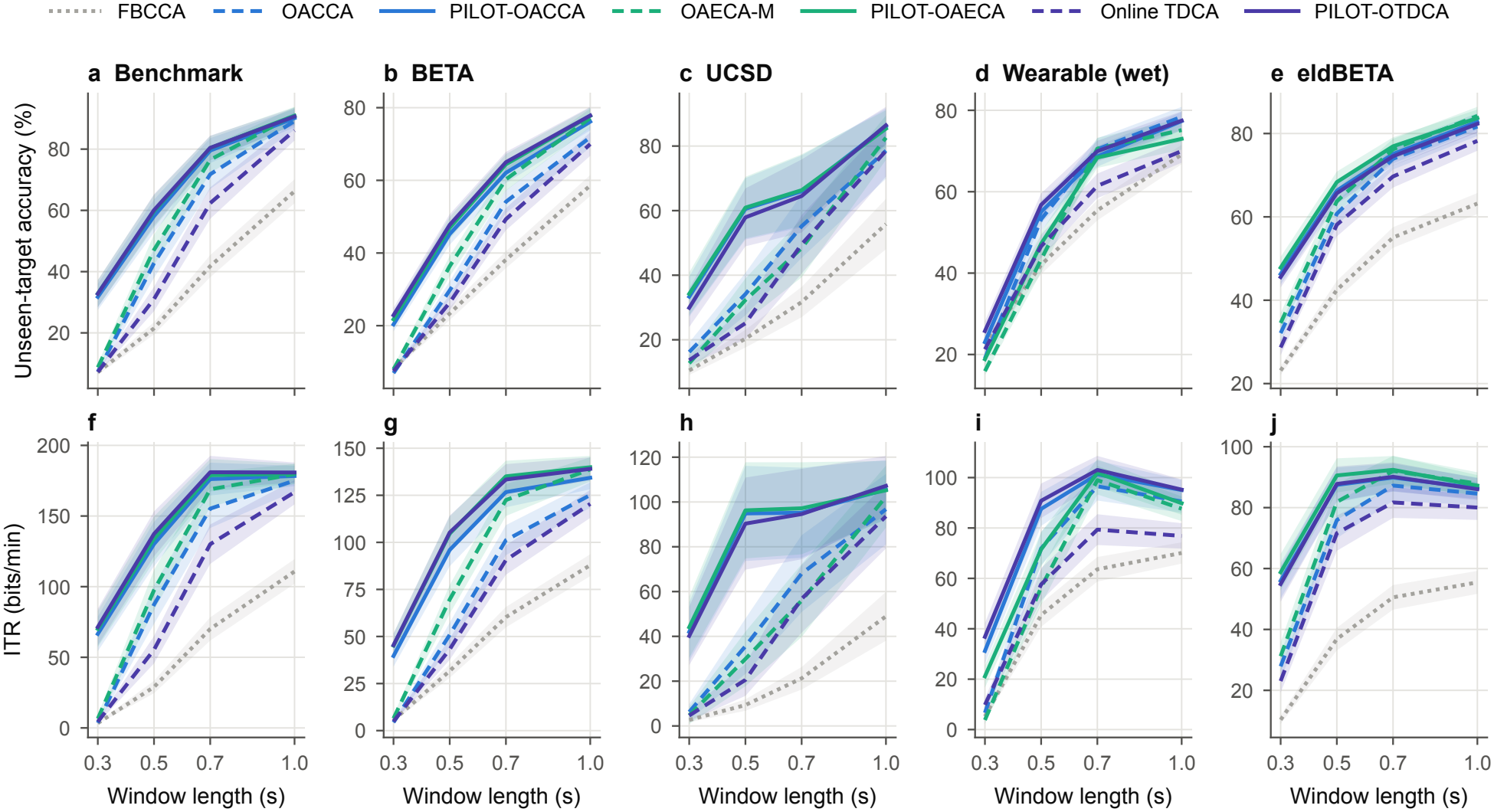
(a–e) Unseen-target accuracy and (f–j) ITR as functions of window length. The advantage of PILOT was largest at 0.3 and 0.5 s and smaller at longer windows. ITR is computed from each subject’s all-target accuracy with a selection time of window length plus 0.5 s. Line styles as in Fig. 4; bands are *±*1 SEM across subjects.

The higher accuracy at short windows translated into a higher communication rate. At 0.5 s, PILOT significantly raised the ITR of all three hosts on all five datasets, by 8.7 to 82.0 bits/min in the 15 comparisons (all *p <* 0.006). PILOT-OAECA raised the ITR of OAECA-M from 97.5 to 133.9 bits/min on Benchmark and from 69.7 to 104.6 on BETA, and by 66.4, 15.1 and 8.7 bits/min on UCSD, the wearable dataset and eldBETA. At 0.3 s, the 15 increases were 17.3 to 67.0 bits/min (all *p <* 0.01). PILOT could therefore approach or exceed the peak ITR of a host with a shorter window. On Benchmark and BETA, OAECA-M reached its peak of 179.7 and 138.7 bits/min at 1.0 s, whereas PILOT-OAECA already reached 178.9 and 135.1 bits/min at 0.7 s. Online TDCA reached its peak of 166.9 and 120.4 bits/min at 1.0 s, and PILOT-OTDCA at 0.7 s was significantly higher, at 181.0 and 133.4 bits/min (*p* = 0.0060 and 3.9 × 10^−4^).

At longer windows, the hosts’ own pseudo-labels were already more accurate, and the advantage of PILOT decreased. On Benchmark, the accuracy of the CCA pseudo-labels rose from 7% at 0.3 s to 66% at 1.0 s. At 1.0 s, the difference between PILOT-OAECA and OAECA-M was *−*0.5 to +2.8 points on Benchmark, BETA, UCSD and eldBETA and not significant (*p ≥* 0.21), and OACCA improved significantly only on BETA and UCSD, by 4.3 and 7.5 points (*p ≤* 0.016). On the wearable dataset, PILOT-OAECA and PILOT-OACCA were 1.1 to 2.2 points less accurate than their hosts at 0.7 and 1.0 s (*p <* 0.04). Online TDCA still benefited from PILOT at 1.0 s, with gains of 4.1 to 7.9 points on the five datasets (all *p ≤* 0.002). With a fixed window, PILOT therefore raised the peak ITR of online TDCA by 8.4 to 23.7 bits/min (all *p ≤* 0.006) and that of OACCA and OAECA by 2.6 to 9.2 and 0.3 to 2.9 bits/min, significantly on three datasets for OACCA and only on the wearable dataset for OAECA (*p* = 0.040).

### 5.6. Causal dynamic stopping

Table 6 gives the ITR, the stopping time and the all-target accuracy of each method under CDS. PILOT converted its accuracy advantage at short windows into a higher ITR for all three hosts on all five datasets. The 15 increases ranged from 2.0 to 36.0 bits/min, and 14 of them were significant (*p ≤* 0.020; 13 after Holm correction). On Benchmark and BETA, PILOT raised the ITR of OACCA by 15.7 and 17.2 bits/min, that of OAECA-M by 20.9 and 10.3 bits/min and that of online TDCA by 36.0 and 29.5 bits/min (all *p <* 0.001). On the external datasets, the increases were 15.1 to 23.4 bits/min on UCSD, 2.0 to 22.1 on the wearable dataset and 5.8 to 11.8 on eldBETA, all significant except that over OAECA-M on the wearable dataset (*p* = 0.30). The highest ITR on every dataset was that of a PILOT variant, 5.8 to 18.3 bits/min above the highest among FBCCA and the three hosts (*p ≤* 0.020).

**Table 6:** Causal dynamic stopping (CDS) on the five datasets, mean *±* SD across subjects. PILOT raised the ITR of every host on every dataset. The threshold of each method was selected on another dataset (Section 4.2) and is listed in Supplementary Table S6. Bold: highest ITR per dataset. Asterisks mark a difference, in either direction, between a PILOT variant and its host by a paired two-sided Wilcoxon signed-rank test with Holm correction over the nine comparisons per dataset: *^∗^p <* 0.05, *^∗∗^p <* 0.01, *^∗∗∗^p <* 0.001.

| Method | Benchmark | BETA | UCSD | Wearable (wet) | eldBETA |
|  | *n* = 35 | *n* = 70 | *n* = 10 | *n* = 102 | *n* = 100 |
|---|---|---|---|---|---|
| *ITR (bits/min)* |  |  |  |  |  |
| FBCCA | 111.6 ± 52.7 | 88.9 ± 50.1 | 48.2 ± 34.1 | 70.3 ± 42.9 | 58.9 ± 44.4 |
| pCIR | 91.2 ± 64.4 | 61.8 ± 46.2 | 74.4 ± 46.3 | 43.0 ± 39.7 | 38.8 ± 36.4 |
| OACCA | 190.5 ± 61.6 | 131.2 ± 65.6 | 97.2 ± 50.4 | 92.3 ± 47.9 | 91.4 ± 45.4 |
| PILOT-OACCA | 206.2 ± 63.5<sup>***</sup> | 148.4 ± 67.2<sup>***</sup> | 117.6 ± 57.4<sup>*</sup> | 99.3 ± 58.9<sup>**</sup> | 99.4 ± 55.6<sup>**</sup> |
| OAECA-M | 187.9 ± 46.7 | 143.9 ± 58.0 | 103.2 ± 44.4 | 89.2 ± 52.0 | 95.4 ± 45.3 |
| PILOT-OAECA | **208.8** ± 62.9<sup>\*\*\*</sup> | **154.3** ± 68.3<sup>\*\*</sup> | **118.2** ± 56.5 | 91.3 ± 59.2 | **101.2** ± 55.4<sup>\*\*</sup> |
| online TDCA | 171.9 ± 54.7 | 121.8 ± 63.9 | 94.6 ± 46.5 | 79.5 ± 54.4 | 86.2 ± 48.0 |
| PILOT-OTDCA | 207.8 ± 69.6<sup>***</sup> | 151.4 ± 70.3<sup>***</sup> | 118.0 ± 63.1<sup>*</sup> | **101.6** ± 63.2<sup>\*\*\*</sup> | 98.0 ± 58.2<sup>***</sup> |
| *Stopping time (s)* |  |  |  |  |  |
| FBCCA | 0.99 ± 0.01 | 0.99 ± 0.02 | 0.97 ± 0.01 | 1.00 ± 0.00 | 0.84 ± 0.07 |
| pCIR | 0.80 ± 0.07 | 0.99 ± 0.01 | 0.97 ± 0.03 | 0.71 ± 0.07 | 0.87 ± 0.07 |
| OACCA | 0.81 ± 0.11 | 0.87 ± 0.08 | 0.99 ± 0.01 | 0.96 ± 0.04 | 0.91 ± 0.09 |
| PILOT-OACCA | 0.78 ± 0.12<sup>***</sup> | 0.84 ± 0.10<sup>***</sup> | 0.84 ± 0.12<sup>*</sup> | 0.76 ± 0.11<sup>***</sup> | 0.68 ± 0.13<sup>***</sup> |
| OAECA-M | 0.94 ± 0.06 | 0.96 ± 0.04 | 0.99 ± 0.01 | 0.96 ± 0.05 | 0.89 ± 0.10 |
| PILOT-OAECA | 0.77 ± 0.12<sup>***</sup> | 0.83 ± 0.11<sup>***</sup> | 0.83 ± 0.11<sup>*</sup> | 0.75 ± 0.10<sup>***</sup> | 0.66 ± 0.13<sup>***</sup> |
| online TDCA | 0.96 ± 0.05 | 0.99 ± 0.02 | 0.99 ± 0.01 | 0.95 ± 0.05 | 0.91 ± 0.09 |
| PILOT-OTDCA | 0.71 ± 0.12<sup>***</sup> | 0.79 ± 0.11<sup>***</sup> | 0.78 ± 0.13<sup>*</sup> | 0.71 ± 0.13<sup>***</sup> | 0.64 ± 0.12<sup>***</sup> |
| *All-target accuracy (%)* |  |  |  |  |  |
| FBCCA | 66.1 ± 21.6 | 56.7 ± 21.9 | 55.2 ± 21.9 | 67.4 ± 24.0 | 62.6 ± 22.9 |
| pCIR | 50.9 ± 23.6 | 43.8 ± 22.5 | 68.3 ± 26.6 | 45.5 ± 20.8 | 50.2 ± 23.8 |
| OACCA | 85.1 ± 16.9 | 68.2 ± 23.3 | 79.8 ± 24.9 | 76.3 ± 25.3 | 80.5 ± 22.0 |
| PILOT-OACCA | 88.0 ± 16.0<sup>**</sup> | 73.2 ± 20.6<sup>***</sup> | 82.9 ± 21.0 | 72.7 ± 23.2<sup>***</sup> | 76.2 ± 21.0<sup>***</sup> |
| OAECA-M | 90.4 ± 14.8 | 76.6 ± 21.5 | 83.4 ± 20.3 | 73.2 ± 29.3 | 81.9 ± 21.6 |
| PILOT-OAECA | 88.4 ± 15.7<sup>**</sup> | 74.4 ± 20.4<sup>**</sup> | 83.2 ± 20.6 | 68.5 ± 25.5<sup>***</sup> | 76.6 ± 20.6<sup>***</sup> |
| online TDCA | 85.8 ± 19.0 | 68.6 ± 26.4 | 79.2 ± 22.7 | 67.9 ± 30.0 | 77.4 ± 23.7 |
| PILOT-OTDCA | 85.2 ± 16.5 | 72.2 ± 20.4<sup>*</sup> | 80.3 ± 22.9 | 71.4 ± 23.3 | 74.3 ± 21.4<sup>***</sup> |

PILOT increased the ITR mainly by reaching the required reliability earlier. The three variants stopped on average at 0.64 to 0.84 s and their hosts at 0.81 to 0.99 s, and the variants were earlier in all 15 comparisons (*p ≤* 0.002). OACCA already stopped early on Benchmark and BETA, at 0.81 and 0.87 s, and here PILOT also raised the all-target accuracy by 2.9 and 5.0 points (*p ≤* 0.0012). In the other 13 comparisons, the all-target accuracy changed by *−*5.3 to +3.5 points, and the shorter selection time outweighed the losses. The advantage of PILOT also did not depend on the selected threshold. For all three hosts on all five datasets, the speed–accuracy curve of PILOT lay above that of the host at every mean stopping time up to 0.9 s (Supplementary Fig. S3), so PILOT was more accurate at the same stopping time.

Compared with a fixed window, CDS further raised the ITR of PILOT on four of the five datasets (Supplementary Table S6). The ITR of the three variants under CDS exceeded their highest fixed-window ITR by 26.8 to 28.8, 12.4 to 14.4 and 7.9 to 9.6 bits/min on Benchmark, BETA and eldBETA (all *p ≤* 0.0036) and by 10.8 to 13.0 bits/min on UCSD, where the increase was significant for PILOT-OAECA (*p* = 0.049). On the wearable dataset, CDS brought no further increase for the hosts or for PILOT.

### 5.7. Interpretation of the prior

Fig. 6a–c compares the templates generated by the prior with the measured responses of new subjects. The prior reproduced their average response at unseen frequencies. On Benchmark, the templates for three unseen frequencies closely matched the average responses of the 35 new subjects, with correlations of 0.79 to 0.88 in the first sub-band. Neither the data of these subjects nor data at these frequencies were used to fit the prior, so the learned response generalized to new users and new frequencies at the same time.

**Figure 6:**
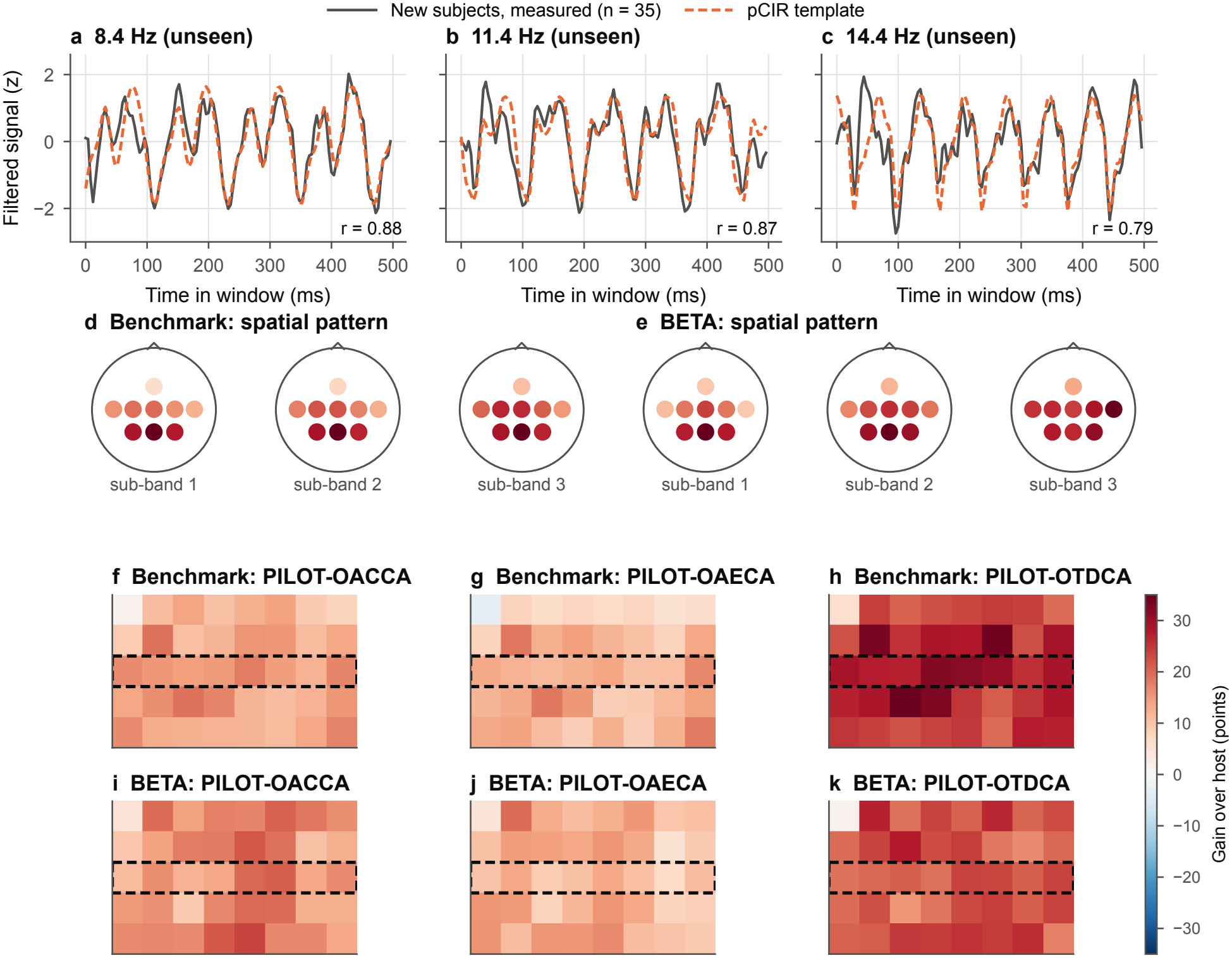
Templates, spatial filters and per-target gains of the prior. The templates of the prior matched the average responses at unseen frequencies, its spatial filter was occipital, and its gain extended to the unseen targets. (a–c) Spatially filtered response of new subjects at three unseen frequencies, solid, and the template generated by the prior of each subject’s fold, dashed; Benchmark, sub-band 1, 0.5 s, averaged over the test subjects of all folds, *n* = 35. Signals are standardized; *r* is the correlation. (d,e) Activation patterns of the shared spatial filter in sub-bands 1–3 on Benchmark and BETA. Each pattern is the covariance of the source subjects’ trials times the filter, averaged over folds, aligned in sign to Oz and scaled to its maximum. (f–k) Accuracy of the three PILOT variants minus that of their hosts at each target at 0.5 s, laid out on the 5 × 8 speller; the dashed box marks the row of unseen targets. Accuracies are pooled over subjects and presentation orders.

It can be seen from Fig. 6d,e that the spatial filter of the prior was consistent with the occipital origin of the SSVEP. Its activation pattern, the source covariance multiplied by the filter, peaked at Oz with O1 and O2 next and decreased towards Pz in all three lower sub-bands.

The gain of PILOT extended over the whole stimulus set. Fig. 6f–k shows how the accuracy of each target changed when PILOT was added to the three hosts. Of the 240 changes on Benchmark and BETA, one per target and host, 239 were increases, including those at all unseen targets; the only exception was the 8.0 Hz target on Benchmark, where PILOT-OAECA was 3.2 points below OAECA-M. Even when the prior was fitted on all targets of the source subjects, the unseen-target accuracy of PILOT-OAECA changed by only *−*0.2 to +2.2 points on Benchmark, BETA, UCSD and the wearable dataset (Supplementary Section S8). The gain of PILOT was thus not limited to the frequencies present in the source data.

### 5.8. Sensitivity analyses

Varying the proportion of unseen targets, the number of source subjects, the hyperparameters and the frequency of target use at 0.5 s showed that the gain of PILOT persisted when most of the stimulus set was unseen and when few source subjects were available, and that it did not depend on the exact hyperparameter values.

#### Proportion of unseen targets

We increased the number of unseen targets among the 40 from eight to 20 and 32, following the Grid distributions of [25], namely a checkerboard of 20 targets and the complement of the default eight targets. Fig. 7a,b shows that the gain of PILOT over all three hosts remained when most of the stimulus set was unseen. With 20 and 32 unseen targets, the three PILOT variants exceeded their hosts by 8.7 to 23.4 points on Benchmark (*p ≤* 0.0013) and by 7.9 to 21.0 points on BETA (*p <* 10^−5^), with at least 74% of the subjects higher in every comparison. Data from source subjects at only eight frequencies were thus sufficient for PILOT to improve recognition at the other 32. With fewer seen targets the prior itself became weaker. pCIR still exceeded FBCCA by 6.7 and 6.9 points on Benchmark (*p* = 0.029 and 0.032) but was close to it on BETA, with differences of +1.2 and *−*0.5 points (*p* = 0.27 and 0.67). Fusion also contributed less. PILOT-OACCA still exceeded OACCA+T by 1.0 to 5.5 points, significantly in three of the four comparisons (*p ≤* 0.011), whereas PILOT-OAECA was 1.0 to 1.8 points below OAECA+T in both settings on Benchmark and with 32 unseen targets on BETA (*p ≤* 0.01).

**Figure 7:**
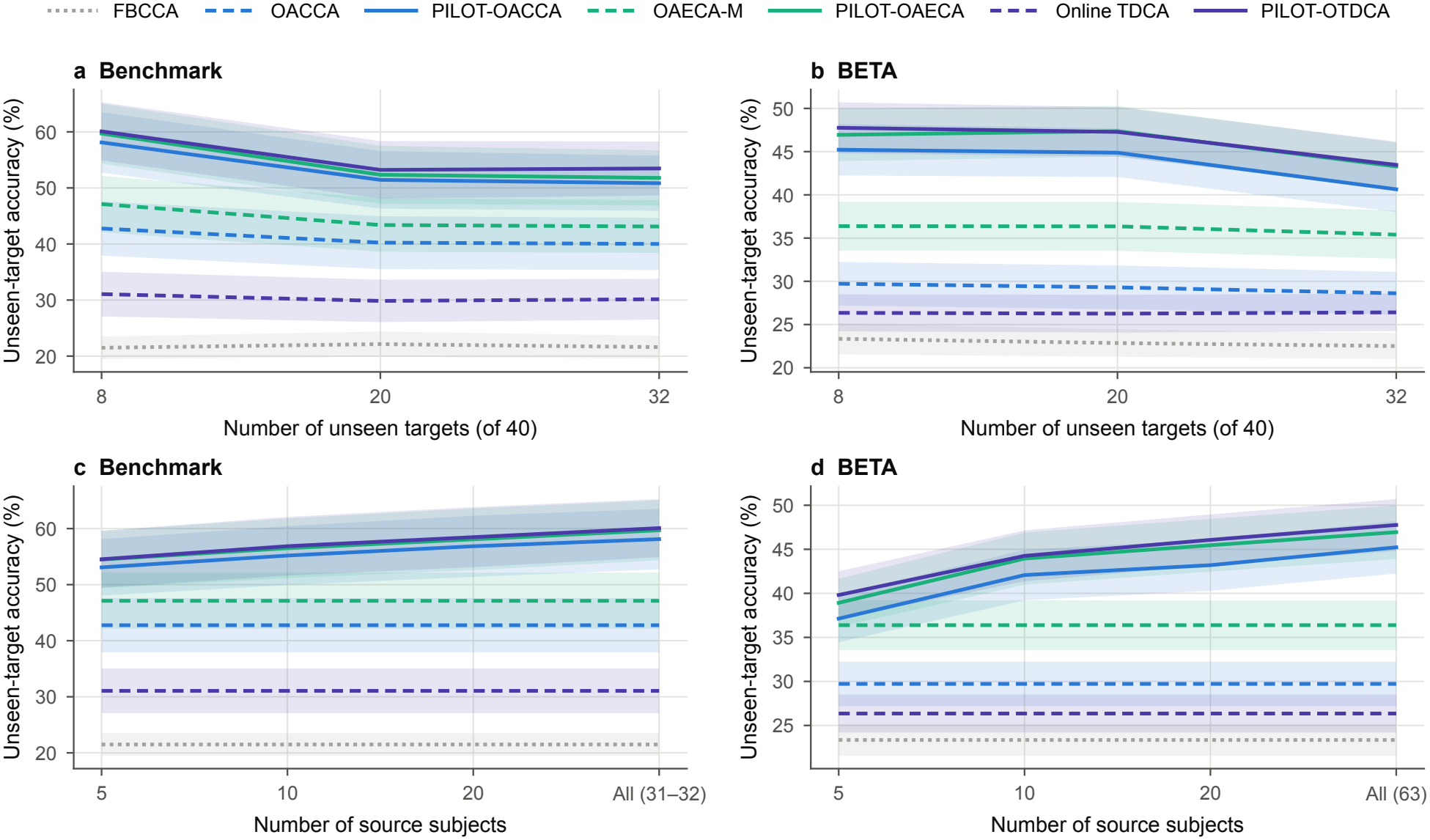
Unseen-target accuracy at 0.5 s as a function of (a,b) the number of unseen targets among 40, following the Grid distributions of [25], and (c,d) the number of source subjects used to fit the prior, each averaged over three random draws. The gain of PILOT persisted with more unseen targets and fewer source subjects. The unseen sets differ between the points in (a,b). Lines are means across subjects and bands are *±*1 SEM (*n* = 35 and 70).

#### Number of source subjects

In each fold, we fitted the prior on 5, 10 or 20 subjects drawn without replacement from the source subjects, drew each number three times and averaged the accuracy of each test subject over the three draws. The resulting unseen-target accuracies are plotted in Fig. 7c,d. Ten source subjects were sufficient for most of the gain. With ten, the three PILOT variants exceeded their hosts by 9.4 to 25.8 points on Benchmark (*p ≤* 0.0014) and by 7.6 to 17.9 points on BETA (*p <* 10^−4^), which was 72% to 89% of the gain with all source subjects. With only five, the gains on Benchmark were still 7.4 to 23.5 points (*p ≤* 0.0045). On BETA, pCIR fitted on five source subjects was 7.1 points below FBCCA (*p* = 0.0013), yet PILOT still improved OACCA and online TDCA by 7.4 and 13.5 points (*p <* 10^−5^); the gain over OAECA-M was 2.5 points and no longer significant (*p* = 0.14).

#### Hyperparameters

On Benchmark, we changed one setting at a time, namely the re-estimation interval *E* of the teacher, the rank *D* of the kernel basis or the kernel length *L* in samples. Table 7 reports the results. Across all seven settings including the default, PILOT improved OACCA, OAECA-M and online TDCA by 13.6 to 16.6, 11.0 to 13.7 and 27.6 to 30.7 points, respectively (all *p <* 0.001), and the accuracy of the three PILOT variants differed from that of the default by only *−*1.7 to +1.7 points. The teacher alone was more sensitive, with changes of *−*1.8 to +3.2 points, so combining it with a host reduced the dependence on the hyperparameters. The default settings were kept unchanged after these analyses.

**Table 7:** Hyperparameter sensitivity on Benchmark at 0.5 s. Difference in unseen-target accuracy in percentage points, with the paired two-sided Wilcoxon *p*, *n* = 35. The first column compares pCIR-OA under each setting with the default of *E* = 10, *D* = 3 and *L* = 90, and the other three columns compare the three PILOT variants with their hosts under each setting.

|  | pCIR-OA | PILOT − host |  |  |
| Setting | vs. default | OACCA | OAECA-M | online TDCA |
|---|---|---|---|---|
| Default | — | +15.35 (1.5 × 10<sup>−4</sup>) | +12.58 (2.0 × 10<sup>−4</sup>) | +29.02 (4.2 × 10<sup>−6</sup>) |
| *E* = 5 | +0.44 (0.018) | +15.43 (1.4 × 10<sup>−4</sup>) | +12.84 (1.8 × 10<sup>−4</sup>) | +29.12 (4.2 × 10<sup>−6</sup>) |
| *E* = 20 | −0.68 (0.0012) | +15.08 (1.4 × 10<sup>−4</sup>) | +11.95 (2.1 × 10<sup>−4</sup>) | +28.51 (4.3 × 10<sup>−6</sup>) |
| *D* = 1 | −1.81 (0.11) | +13.64 (6.2 × 10<sup>−4</sup>) | +10.95 (9.7 × 10<sup>−4</sup>) | +27.61 (5.8 × 10<sup>−7</sup>) |
| *D* = 5 | +2.43 (2.5 × 10<sup>−4</sup>) | +15.54 (1.8 × 10<sup>−4</sup>) | +12.92 (1.4 × 10<sup>−4</sup>) | +29.55 (8.6 × 10<sup>−8</sup>) |
| *L* = 60 | +3.20 (0.016) | +16.64 (4.9 × 10<sup>−5</sup>) | +13.74 (1.7 × 10<sup>−4</sup>) | +30.68 (7.5 × 10<sup>−7</sup>) |
| *L* = 120 | +1.75 (0.14) | +15.42 (1.1 × 10<sup>−4</sup>) | +12.84 (2.9 × 10<sup>−4</sup>) | +29.73 (1.6 × 10<sup>−6</sup>) |

#### Imbalanced target use

When target use followed a Zipf distribution or unseen targets occurred less often, the gain of PILOT was similar to that with balanced use. In balanced and in both kinds of imbalanced streams, PILOT-OAECA exceeded OAECA-M by 14.4 to 15.7 points on Benchmark, 12.3 to 13.2 on BETA and 3.6 to 3.8 on the wearable dataset (all *p <* 0.004; Supplementary Section S4).

### 5.9. Computational cost

Timing each step on one CPU thread showed that the computational cost of PILOT was compatible with online use. The teacher added about 15 ms per trial on average, which raised the time per trial from 2.1 to 17.1 ms for OACCA, from 5.5 to 20.5 ms for OAECA and from 48.8 to 64.2 ms for online TDCA. Most of this time was spent on the re-estimation every ten trials, which took 135 to 149 ms within a Benchmark session and grew linearly with the number of past trials, to 244 ms with 960. The re-estimation thus fitted within the 0.5 s gaze-shifting interval and delayed no decision (Supplementary Section S7).

## 6. Discussion

### 6.1. Why a population prior improves online adaptation

At short windows, online adaptation is limited mainly by the accuracy of its pseudo-labels. At 0.5 s, the pseudo-labels with which the three hosts updated their models were correct on only 26 to 33% of the trials on Benchmark, BETA and UCSD and on 42 to 60% on the wearable dataset and eldBETA. PILOT improved these labels with the data of other users. In 14 of the 15 comparisons across the three hosts and five datasets, the teacher made the pseudo-labels significantly more accurate (Section 5.3). A teacher needs to be more accurate than the labels it replaces, not accurate in absolute terms, so even a prior of limited accuracy can bring a large gain. On BETA, the zero-calibration prior was only 2.5 points more accurate than FBCCA, yet as a teacher adapted online it raised the three hosts by 9.5 to 15.6 points. This effect depends on population knowledge. With the population prior removed and the rest unchanged, PILOT-OAECA was less accurate than the host alone on Benchmark and BETA (Section 5.2).

The prior and the host have complementary strengths. The prior constrains the templates of all targets through one shared impulse response and needs only a few trials to adapt to a new user. The host learns a more flexible user-specific model but must first accumulate enough correctly labeled trials. Their combination gives PILOT a high accuracy early in use that continues to rise. On Benchmark, it raised the unseen-target accuracy of the three hosts at the first presentation of each target from between 23.7 and 26.9% to between 47.7 and 48.2%, and accuracy rose by a further 13.4 to 15.7 points by the last presentation (Section 5.4). When the window was extended to 1.0 s, the pseudo-labels of the hosts were already fairly accurate, and the gain for OACCA and OAECA decreased accordingly, whereas the gain for online TDCA remained significant on all five datasets (Section 5.5). The gain of PILOT is therefore concentrated at the short windows that matter most for high-speed BCIs and, with 40 targets, is present from the first selection of each target.

The two routes allow PILOT to suit different hosts and data. As a teacher, the prior changes what the host learns; as a fused scorer, it adds information from outside the host to each decision. On UCSD, where the prior was far more accurate than the pseudo-labels of the hosts, label replacement contributed more. On the wearable dataset, the teacher raised the accuracy of OAECA’s labels by only 5.0 points and label replacement did not improve its accuracy, but score fusion still did. Using both routes gave the highest accuracy in 14 of the 15 cases (Section 5.3), so PILOT does not require a route to be selected for each host or dataset.

### 6.2. Relation to existing decoding methods

PILOT applies to a setting that existing cross-subject methods cannot handle. Cross-subject deep networks [17–19] need labeled trials of source subjects at every target and have one output unit per training stimulus, so they cannot output a frequency absent from the source data. The population prior generates templates from the frequency and phase of a stimulus and can recognize such frequencies. Calibrated methods such as TRCA and TDCA reach higher ITRs [5, 7], but every user must first provide labeled trials of every target, whereas PILOT needs no labeled trial from a new user.

PILOT improves online adaptive methods rather than replacing them. OACCA, OAECA and online TDCA [30] differ in their models and update rules, and all three reached a higher mean accuracy on all five datasets when the same prior was attached (Section 5.1). PILOT only requires a host to learn from pseudo-labels and to output a score for each target, so it can also be combined with future online methods that meet these two conditions.

### 6.3. Implications for practical systems

PILOT reduces the data that an SSVEP system needs for new users and new commands. A new user provides no labeled trials and can use the system from the first trial. The prior can be fitted on earlier users of the same system, and 10 source subjects already gave most of the gain. The source data also need not cover all commands, as a prior fitted on 8 frequencies improved the recognition of the other 32 (Section 5.8). Designers can therefore add commands within the covered band without recording new source data at the added frequencies. The teacher adds only about 15 ms of computation per trial on average and delays no decision (Section 5.9).

### 6.4. Limitations and future work

This study has two limitations, which also indicate directions for future work. First, the templates of the prior are phase-locked, so the source data should be recorded with the same hardware, stimulus presentation and latency as the target system. The gain of PILOT does not carry over to recordings with a different or variable latency, such as those of another dataset or of dry electrodes (Supplementary Section S8). Phase-robust features, such as the trajectories of a fixed-phase template sliding along the EEG [56], may relax this requirement. Second, the prior generalizes to unseen frequencies between seen ones, but its gain does not extend consistently beyond the seen band (Supplementary Section S8). Priors that extrapolate would also allow commands to be added outside this band.

## 7. Conclusion

This work studied doubly-unseen online (DUO) SSVEP decoding, in which neither the new user nor some of the stimulus frequencies appear in the training data, and established a causal protocol for evaluating it. To address this problem, we proposed PILOT, a plug-in framework that brings the data of other users into existing online adaptive methods. The population prior of PILOT shares an impulse response and a spatial filter across users and stimuli and can therefore generate templates for a new user at unseen frequencies within the seen band. The prior adapts online from the unlabeled trials of the new user and serves the host as a pseudo-label teacher and a fused scorer. At 0.5 s, the most accurate method on each of the five public datasets was a PILOT variant. PILOT raised the unseen-target accuracy of three hosts by 1.8 to 32.8 points, significantly in 14 of 15 comparisons, and their ITR by 8.7 to 82.0 bits/min, significantly in all 15. With 40 targets, this advantage was present from the first selection of each target. The accuracy of PILOT also continued to rise during use, by 11.6 to 25.0 points from the first to the last presentation of the targets across the five datasets. Under causal dynamic stopping, PILOT raised the ITR of the three hosts by 2.0 to 36.0 bits/min, and the highest ITR on every dataset was that of a PILOT variant. These results show that data from earlier users of a system can improve online adaptation for a new user, without labeled trials from the new user and without source data at every command. Future work will test PILOT in online sessions with feedback and develop priors that transfer across recording setups and extrapolate beyond the seen band.

## CRediT authorship contribution statement

**Jincheng Hu:** Conceptualization, Methodology, Software, Formal analysis, Investigation, Writing – original draft. **Jiaxin Li:** Conceptualization, Methodology, Software, Validation, Visualization, Writing – original draft. **Ping Xie:** Conceptualization, Funding acquisition, Supervision, Writing – review & editing. **Sha Wang and Mengchen Liu:** Data curation, Validation, Writing – review & editing. **Guoqian Jiang:** Conceptualization, Formal analysis, Supervision, Writing – review & editing.

## Data availability

Benchmark [3], BETA [4], the UCSD 12-target dataset [34], the wearable SSVEP dataset [53] and eldBETA [54] are public datasets. In the wearable dataset we treated the electrode index documented as wet as the dry recording, and vice versa (Section 4.1 and Supplementary Section S1). The code is available at https://github.com/123jc-hu/PILOT-SSVEP.

## Declaration of generative AI and AI-assisted technologies in the manuscript preparation process

During the preparation of this work the authors used Claude (Anthropic) to improve the language and readability of the manuscript. After using this tool, the authors reviewed and edited the content as needed and take full responsibility for the content of the published article.

## Appendix A. Supplementary material

Supplementary material associated with this article contains the evidence on the electrode index of the wearable dataset (Section S1), the implementation and reproduction of the baselines (Section S2), the gains of PILOT over its hosts (Section S3), further analyses of the teacher (Section S4), the results at each window length (Section S5), the thresholds and speed–accuracy curves under dynamic stopping (Section S6), the computational cost (Section S7), and the conditions of use of the prior, including the dry recordings (Section S8).

## Acknowledgements

This work was supported by the National Natural Science Foundation of China (62471429).

## Supplementary material

Section and equation numbers without the prefix S refer to the main text.

### S1. Electrode index of the wearable dataset

We read the two electrode indices of the wearable dataset [1] in the opposite way to its documentation; this section gives the evidence. The data files store the two electrode types along one dimension, documented as 1 for wet and 2 for dry. Fig. S1 compares the two indices subject by subject on four measures, all computed from the raw files: the impedance in Impedance.mat, averaged over 8 channels and 10 blocks as in [1]; the standard deviation of the raw epochs after removing each epoch’s mean; the Welch power at 50 Hz; and the all-target accuracy of FBCCA at 1 s over 12 targets, with a latency of 0.14 s and all 8 channels. Table S1 sets the means beside the values reported for dry and wet electrodes in [1]. On every measure, index 1 matches the reported dry electrode and index 2 the reported wet electrode. The FBCCA accuracies of [1] were obtained with parameters optimized separately for each electrode type, which explains their higher values; standard CCA uses the same settings in both studies. We therefore treated index 1 as dry and index 2 as wet. On the dry recordings, OACCA was less accurate than FBCCA at 0.5 s, 17.7% against 20.3% over all targets, so the main text uses the wet recordings only, and Section S8 reports the results on the dry ones.

**Figure S1:**
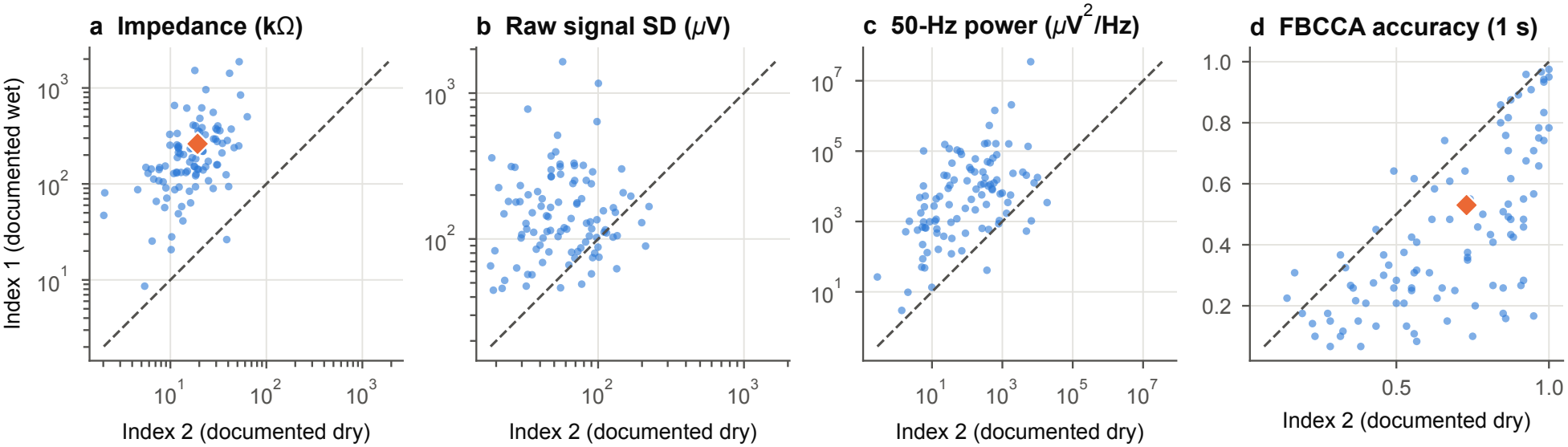
Per-subject comparison of the two electrode indices of the wearable dataset (*n* = 102). Each point is one subject; dashed line: equality. Diamonds: the means reported in [1], plotted as (wet, dry). (a) Impedance; (b) raw signal standard deviation; (c) power at 50 Hz; (d) FBCCA all-target accuracy at 1 s.

**Table S1:**
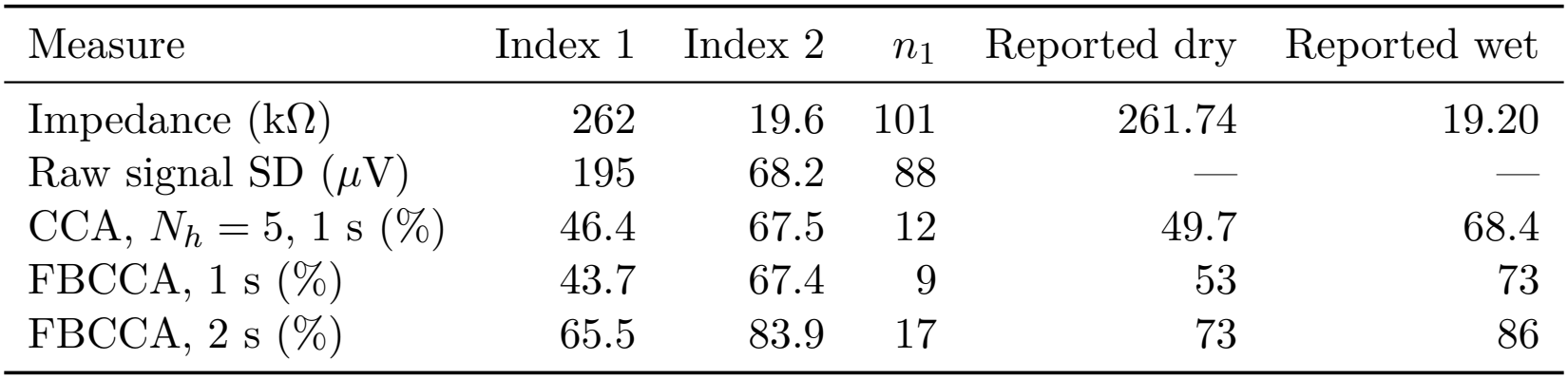
Means over 102 subjects of the two electrode indices, beside the values reported for dry and wet electrodes in [1]. Accuracies are all-target accuracies at the stated data length. *n*_1_: subjects in whom index 1 was higher.

| Measure | Index 1 | Index 2 | *n*<sub>1</sub> | Reported dry | Reported wet |
|---|---|---|---|---|---|
| Impedance (kΩ) | 262 | 19.6 | 101 | 261.74 | 19.20 |
| Raw signal SD (µV) | 195 | 68.2 | 88 | — | — |
| CCA, *N<sub>h</sub>* = 5, 1 s (%) | 46.4 | 67.5 | 12 | 49.7 | 68.4 |
| FBCCA, 1 s (%) | 43.7 | 67.4 | 9 | 53 | 73 |
| FBCCA, 2 s (%) | 65.5 | 83.9 | 17 | 73 | 86 |

### S2. Implementation and reproduction of the baselines

This section lists the parameters of the baselines, explains the zero accuracy of tt-CCA and ott-CCA on two datasets, and compares our implementations of the three hosts with the results reported in the original papers.

#### Parameters

The number of harmonics followed the original papers, with six for CCA [2], two for MSI [3], MEC [4] and tt-CCA [5], and five for FBCCA [6]. CSSFT [7] was used in its FBCCA version with the original rule for choosing the transfer subject, applied to the source subjects of each fold. Its transfer and FBCCA scores were fused by the two formulas of the original, the sum of signed squares, given there for Benchmark, on the 40-target datasets, and the plain sum, given there for UCSD, on the 12- and 9-target datasets. For ott-CCA [5], the update threshold was zero and the initial count was the number of source subjects, as in the original. The reliability threshold of OAECA-M was 0.015 [8].

#### Zero accuracy of tt-CCA and ott-CCA on the 40-target datasets

On Benchmark and BETA, tt-CCA and ott-CCA never selected an unseen target (Table 3 of the main text). In tt-CCA, the score of a seen target contains two template correlations that the score of an unseen target lacks. In all 1680 and 2240 unseen-target trials, the highest score among the seen targets therefore exceeded the highest score among the unseen targets, by at least 0.15 and 0.08 and by a median of 0.71 and 0.67. Until ott-CCA first selects an unseen target, it scores that target as tt-CCA does, so it never built a template for an unseen target.

Two analyses showed that this result depends on the missing templates of the unseen targets and on the number of seen targets. First, with source templates for all 40 targets, the same implementation reached 24.8% and 19.0% on these trials, against 12.7% and 14.3% for CCA with the same number of harmonics. Second, we drew random subsets of the 40 targets as candidates and averaged over 50 draws, as reported in Table S2. With eight unseen candidates, the unseen-target accuracy of tt-CCA rose from zero to 9.1% and 8.4% as the number of seen candidates decreased from 32 to 4. Halving the seen candidates on UCSD, the wearable dataset and eldBETA likewise raised the accuracy from 1.8%, 8.9% and 3.8% to 10.4%, 21.9% and 14.9%.

#### OACCA

Under the original protocol, our implementation reproduced the peak ITRs of CCA and OACCA reported in [9] within 2.2% on Benchmark and BETA.

**Table S2:** Unseen-target accuracy of tt-CCA at 0.5 s with random subsets of the targets as candidates, in %, averaged over 50 draws. The first row contains all 40 targets; the last two rows have the numbers of targets of UCSD and the wearable dataset, and of eldBETA.

| Seen candidates | Unseen candidates | Benchmark | BETA |
|---|---|---|---|
| 32 | 8 | 0.0 | 0.0 |
| 16 | 8 | 0.13 | 0.08 |
| 8 | 8 | 2.0 | 1.8 |
| 4 | 8 | 9.1 | 8.4 |
| 8 | 4 | 2.6 | 2.3 |
| 6 | 3 | 5.3 | 5.2 |

#### OAECA-M

The original takes the number of neighboring frequencies *N*_neig_ of its template estimation from [10], where it was optimized for eTRCA as 12 on Benchmark and 10 on BETA. We used these values, and 5 for the 12- and 9-target datasets, following the rule of [10] that *N*_neig_ is reduced so that the frequency span stays similar, 2.5 Hz against 2.4 Hz on Benchmark. Under its original protocol, our OAECA-M reproduced 62% and 79% of the improvement in accuracy over OACCA at 0.6 s reported in [8] on Benchmark and BETA. The gain of PILOT on the wearable dataset did not depend on the choice of *N*_neig_. When it was selected on the source subjects of each fold, which gave 3 in every fold, OAECA-M rose to 45.5% and the gain of PILOT-OAECA remained 3.9 points (*p* = 0.0018).

#### Online msCCA, msTRCA and TDCA

These methods were translated line by line with the feature combination of the original for each method. Under the original protocol on Benchmark, our implementation reproduced the peak ITR of CCA reported in [11] exactly, 117.99 bits/min, and those of online msCCA, msTRCA and TDCA within 0.8%, 1.8% and 3.5%. On UCSD, which the authors’ code does not cover, our peak ITRs were 28–47% lower. The selection time implied by the reported accuracies and ITRs is close to the window length, so the reported ITRs appear not to include the 1-s interval between trials stated in the protocol, which we included. At the windows where the original reached its peak ITRs, our accuracies differed from the reported ones by *−*2.3 points for online TDCA and +2.4 points for online msTRCA, and were 8.0 points higher for online msCCA and 8.6 points lower for CCA.

### S3. Gains of PILOT over its hosts

Table S3 lists the gains in unseen-target accuracy of PILOT over the three hosts at 0.5 s (Section 5.1). All 15 gains were positive, and in every comparison more than half of the subjects improved. Except for PILOT-OACCA on the wearable dataset, no 95% interval included zero. The intervals were obtained from 10,000 resamples of the subjects.

**Table S3:** Difference in unseen-target accuracy between PILOT and the same host at 0.5 s, in percentage points. The 95% intervals are bootstrap percentile intervals across subjects; *p* is from the paired two-sided Wilcoxon signed-rank test, uncorrected. The last column gives the number of subjects whose accuracy improved and the number of subjects.

| Comparison | Dataset | Gain | 95% interval | *p* | Improved |
|---|---|---|---|---|---|
| PILOT-OACCA − OACCA | Benchmark | 15.4 | 8.0, 22.3 | 1.5 × 10<sup>−4</sup> | 29/35 |
|  | BETA | 15.5 | 11.8, 19.1 | 3.9 × 10<sup>−10</sup> | 60/70 |
|  | UCSD | 26.4 | 14.9, 39.1 | 0.0020 | 10/10 |
|  | Wearable (wet) | 1.8 | −0.6, 4.3 | 0.13 | 55/102 |
|  | eldBETA | 5.5 | 2.7, 8.5 | 7.3 × 10<sup>−4</sup> | 64/100 |
| PILOT-OAECA − OAECA-M | Benchmark | 12.6 | 5.0, 19.4 | 2.0 × 10<sup>−4</sup> | 29/35 |
|  | BETA | 10.6 | 6.8, 14.4 | 5.1 × 10<sup>−7</sup> | 53/70 |
|  | UCSD | 28.6 | 14.1, 44.8 | 0.0020 | 10/10 |
|  | Wearable (wet) | 3.9 | 1.2, 6.5 | 0.0014 | 61/102 |
|  | eldBETA | 4.6 | 2.0, 7.3 | 0.0035 | 62/100 |
| PILOT-OTDCA − online TDCA | Benchmark | 29.0 | 21.1, 36.5 | 4.2 × 10<sup>−6</sup> | 32/35 |
|  | BETA | 21.4 | 17.6, 25.2 | 5.2 × 10<sup>−12</sup> | 62/70 |
|  | UCSD | 32.8 | 20.4, 46.0 | 0.0020 | 10/10 |
|  | Wearable (wet) | 10.2 | 7.5, 12.9 | 1.8 × 10<sup>−11</sup> | 81/102 |
|  | eldBETA | 7.6 | 4.9, 10.3 | 1.4 × 10<sup>−6</sup> | 70/100 |

### S4. Further analyses of the teacher

This section examines where the gain from the teacher comes from, and whether it persists with a weaker prior, with imbalanced target use and under a different assumption of the prior.

#### Controlled pseudo-label accuracy

To separate the accuracy of the labels from their source, we updated the hosts with labels that were correct with probability *q* and otherwise replaced by a randomly chosen incorrect target; OAECA also used these labels directly, without cleaning. On all three datasets tested, the accuracy of the hosts rose monotonically with *q*. From *q* = 0.2 to *q* = 0.8, the unseen-target accuracy of OACCA rose by 18.0, 17.8 and 22.0 points on Benchmark, BETA and the wearable dataset, and that of OAECA by 24.4, 25.8 and 25.6 points. More accurate labels are thus sufficient to raise the accuracy of a host, which is the basis for replacing its pseudo-labels with those of the teacher. The distribution of the errors mattered as well as the accuracy. On the wearable dataset, the labels used by OAECA with the teacher were 47.2% correct and its unseen-target accuracy was 43.5%, whereas random labels that were only 40% correct gave 56.6% (*p* = 5.4 × 10^−11^). OAECA can therefore use more accurate labels on this dataset as well, but the errors of labels given by a model are not random, and such labels helped less than random ones.

#### Label selection inside the teacher

At each re-estimation, the teacher chooses the label of every past trial between the prior and FBCCA by reliability (Section 3.3 of the main text). This selection improved the accuracy of PILOT-OAECA on Benchmark and BETA (Section 5.2 of the main text), but it did not make the labels more accurate. FBCCA labels replaced those of the prior for 30.4%, 33.5%, 36.0% and 39.8% of the past trials on Benchmark, BETA, UCSD and the wearable dataset. On these trials, the FBCCA labels were correct for 19.9%, 21.0%, 21.3% and 44.5%, and the labels of the prior for 33.6%, 28.0%, 46.1% and 46.6%; the difference was significant on the first three datasets (all *p ≤* 0.002) but not on the wearable dataset (*p* = 0.28). Over all past trials, the selected labels were less accurate than those of the prior alone by 3.3, 1.9, 7.7 and 0.6 points. A possible explanation is that the errors of FBCCA differ from those of the prior, so that adopting some of its labels reduces the reinforcement of the prior’s own errors.

#### Relation between prior accuracy and gain

Fig. S2 relates the gain in unseen-target accuracy from the teacher to the accuracy of the zero-calibration prior relative to FBCCA. Overall, a more accurate prior gave a larger gain. On UCSD, Benchmark and BETA, where the prior was more accurate than FBCCA, the teacher raised the three hosts by 24.4 to 27.3, 11.8 to 23.2 and 9.5 to 15.6 points (all *p ≤* 0.002); on eldBETA and the wearable dataset, where it was less accurate, the gains were 2.6 to 4.3 and 0.1 to 9.4 points. For OACCA and OAECA, the order of the five datasets in gain was the same as their order in the accuracy of the prior relative to FBCCA; for online TDCA, only eldBETA and the wearable dataset were reversed.

**Figure S2:**
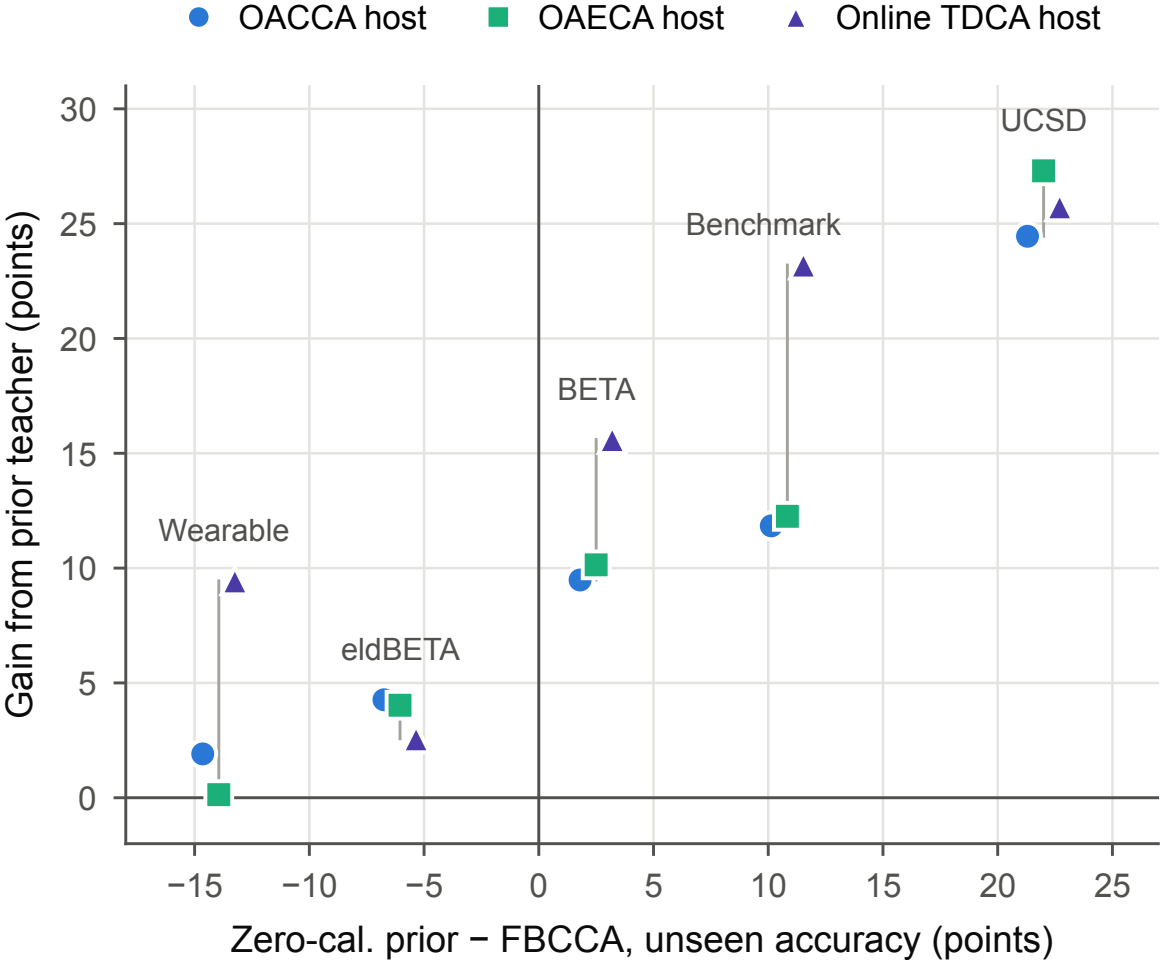
Gain from the teacher against the accuracy of the prior relative to FBCCA. Overall, the gain was larger where the prior was more accurate than FBCCA. Horizontal axis: unseen-target accuracy of the zero-calibration pCIR minus that of FBCCA at 0.5 s. Vertical axis: gain from the teacher; circles show OACCA+T *−* OACCA, squares OAECA+T *−* OAECA-M and triangles OTDCA+T *−* online TDCA. The three markers of a dataset share the same horizontal position and are slightly offset to avoid overlap.

#### Imbalanced target use

In practice, targets are not selected equally often. We drew streams of 60% of each subject’s trials, stratified by target, in which target use followed a Zipf distribution or unseen targets occurred at a quarter of the rate of seen ones, together with a balanced stream of the same length. Each type of stream was drawn ten times, with the trials in fully random order, and the accuracy of each subject was averaged over the ten draws. The gains were similar in the three types of stream, with PILOT-OAECA exceeding OAECA-M by 14.4 to 15.7 points on Benchmark, 12.3 to 13.2 on BETA and 3.6 to 3.8 on the wearable dataset (all *p <* 0.004). On Benchmark and BETA they exceeded the 12.6 and 10.6 points of the full streams, because shorter streams end earlier, where the gain of PILOT was largest on these datasets.

#### Regressors before stimulus onset

For the first 0.22 s of the window, the kernel of the prior extends to times before stimulus onset, where the regressors continue the steady-state sinusoid although the stimulus did not yet flicker. To test the effect of this assumption, we set these regressors to zero and refitted the prior. At 0.3 and 0.5 s, the unseen-target accuracy of PILOT-OAECA changed by +0.27 and +0.66 points on Benchmark (*p* = 0.49 and *p* = 0.93) and by +0.85 and +1.71 points on BETA (*p* = 0.34 and *p* = 0.003); that of the zero-calibration pCIR changed by *−*0.54 and *−*0.77 points on Benchmark (*p* = 0.37 and *p* = 0.12) and by *−*1.88 and +0.36 points on BETA (*p* = 0.0012 and *p* = 0.32). The accuracy of PILOT therefore does not rely on the steady-state assumption before onset.

### S5. Results at each window length

Table S4 lists the unseen-target accuracy and the ITR of PILOT-OAECA and OAECA-M at four window lengths (Section 5.5). The gains of the other two hosts are given in Table S5. On both measures, the gain of every host was largest at 0.3 or 0.5 s on all five datasets.

**Table S4:** Unseen-target accuracy and ITR at four window lengths, means across subjects. The difference is PILOT-OAECA minus OAECA-M, with the paired two-sided Wilcoxon *p* in parentheses, uncorrected. The ITR is computed from the all-target accuracy of each subject, with a selection time of the window length plus 0.5 s.

|  |  | Unseen-target accuracy (%) |  |  | ITR (bits/min) |  |  |
| Dataset | Window (s) | OAECA-M | PILOT | Difference | OAECA-M | PILOT | Difference |
|---|---|---|---|---|---|---|---|
| Benchmark | 0.3 | 8.7 | 32.8 | +24.1 (2.3 × 10<sup>−6</sup>) | 6.5 | 70.1 | +63.6 (5.3 × 10<sup>−8</sup>) |
|  | 0.5 | 47.1 | 59.7 | +12.6 (2.0 × 10<sup>−4</sup>) | 97.5 | 133.9 | +36.4 (5.0 × 10<sup>−5</sup>) |
|  | 0.7 | 76.5 | 80.4 | +3.8 (0.011) | 168.9 | 178.9 | +10.0 (0.031) |
|  | 1.0 | 91.2 | 90.9 | −0.3 (0.85) | 179.7 | 180.0 | +0.3 (0.66) |
| BETA | 0.3 | 8.0 | 21.8 | +13.8 (2.7 × 10<sup>−9</sup>) | 6.5 | 45.2 | +38.7 (5.8 × 10<sup>−11</sup>) |
|  | 0.5 | 36.4 | 46.9 | +10.6 (5.1 × 10<sup>−7</sup>) | 69.7 | 104.6 | +35.0 (5.7 × 10<sup>−9</sup>) |
|  | 0.7 | 60.3 | 64.4 | +4.1 (0.0094) | 122.5 | 135.1 | +12.6 (8.4 × 10<sup>−4</sup>) |
|  | 1.0 | 77.1 | 77.8 | +0.6 (0.93) | 138.7 | 139.9 | +1.2 (0.74) |
| UCSD | 0.3 | 12.7 | 34.2 | +21.5 (0.020) | 4.7 | 44.1 | +39.4 (0.0059) |
|  | 0.5 | 32.3 | 60.9 | +28.6 (0.0020) | 29.9 | 96.3 | +66.4 (0.0020) |
|  | 0.7 | 48.4 | 66.3 | +17.9 (0.0098) | 56.0 | 97.2 | +41.2 (0.0098) |
|  | 1.0 | 82.6 | 85.4 | +2.8 (0.21) | 102.4 | 105.2 | +2.8 (0.25) |
| Wearable (wet) | 0.3 | 15.9 | 18.8 | +2.9 (0.88) | 3.8 | 21.1 | +17.3 (4.1 × 10<sup>−13</sup>) |
|  | 0.5 | 43.3 | 47.2 | +3.9 (0.0014) | 56.4 | 71.5 | +15.1 (1.8 × 10<sup>−8</sup>) |
|  | 0.7 | 70.6 | 68.4 | −2.2 (0.0023) | 99.0 | 101.9 | +2.9 (0.040) |
|  | 1.0 | 75.1 | 73.0 | −2.2 (4.0 × 10<sup>−4</sup>) | 87.6 | 89.8 | +2.2 (0.083) |
| eldBETA | 0.3 | 34.5 | 47.8 | +13.3 (2.3 × 10<sup>−11</sup>) | 31.2 | 58.8 | +27.6 (9.0 × 10<sup>−13</sup>) |
|  | 0.5 | 63.7 | 68.3 | +4.6 (0.0035) | 81.9 | 90.6 | +8.7 (0.0052) |
|  | 0.7 | 76.2 | 76.9 | +0.7 (0.95) | 92.0 | 92.4 | +0.4 (0.64) |
|  | 1.0 | 84.2 | 83.7 | −0.5 (0.27) | 87.9 | 87.2 | −0.7 (0.47) |

**Table S5:** Differences in unseen-target accuracy, in points, and in ITR, in bits/min, between PILOT and the hosts OACCA and online TDCA at four window lengths, with the paired two-sided Wilcoxon *p* in parentheses, uncorrected.

|  |  | PILOT-OACCA − OACCA |  | PILOT-OTDCA − online TDCA |  |
| Dataset | Window (s) | Accuracy | ITR | Accuracy | ITR |
|---|---|---|---|---|---|
| Benchmark | 0.3 | +24.5 (9.3 × 10<sup>−7</sup>) | +63.0 (4.4 × 10<sup>−8</sup>) | +25.5 (5.6 × 10<sup>−7</sup>) | +67.0 (6.4 × 10<sup>−9</sup>) |
|  | 0.5 | +15.4 (1.5 × 10<sup>−4</sup>) | +42.8 (2.4 × 10<sup>−5</sup>) | +29.0 (4.2 × 10<sup>−6</sup>) | +82.0 (8.6 × 10<sup>−8</sup>) |
|  | 0.7 | +7.7 (1.0 × 10<sup>−4</sup>) | +20.9 (4.4 × 10<sup>−4</sup>) | +18.0 (8.2 × 10<sup>−7</sup>) | +51.0 (8.0 × 10<sup>−9</sup>) |
|  | 1.0 | +0.9 (0.15) | +3.3 (0.19) | +4.6 (1.4 × 10<sup>−4</sup>) | +13.9 (2.9 × 10<sup>−5</sup>) |
| BETA | 0.3 | +13.4 (3.3 × 10<sup>−10</sup>) | +35.3 (4.7 × 10<sup>−12</sup>) | +15.4 (1.3 × 10<sup>−10</sup>) | +40.5 (5.5 × 10<sup>−12</sup>) |
|  | 0.5 | +15.5 (3.9 × 10<sup>−10</sup>) | +45.1 (8.1 × 10<sup>−11</sup>) | +21.4 (5.2 × 10<sup>−12</sup>) | +62.0 (4.9 × 10<sup>−12</sup>) |
|  | 0.7 | +8.0 (3.0 × 10<sup>−7</sup>) | +25.5 (6.8 × 10<sup>−9</sup>) | +15.7 (1.6 × 10<sup>−11</sup>) | +42.8 (5.8 × 10<sup>−12</sup>) |
|  | 1.0 | +4.3 (8.1 × 10<sup>−4</sup>) | +9.2 (1.9 × 10<sup>−4</sup>) | +7.9 (7.8 × 10<sup>−7</sup>) | +18.6 (6.3 × 10<sup>−8</sup>) |
| UCSD | 0.3 | +17.1 (0.0098) | +35.8 (0.0039) | +16.2 (0.020) | +35.5 (0.0098) |
|  | 0.5 | +26.4 (0.0020) | +59.3 (0.0020) | +32.8 (0.0020) | +69.8 (0.0020) |
|  | 0.7 | +10.8 (0.014) | +27.2 (0.0059) | +14.9 (0.014) | +37.8 (0.0098) |
|  | 1.0 | +7.5 (0.016) | +8.8 (0.020) | +7.9 (0.0020) | +13.6 (0.0020) |
| Wearable (wet) | 0.3 | +4.0 (0.59) | +24.5 (3.9 × 10<sup>−9</sup>) | +4.5 (0.069) | +27.0 (3.7 × 10<sup>−13</sup>) |
|  | 0.5 | +1.8 (0.13) | +15.7 (3.8 × 10<sup>−9</sup>) | +10.2 (1.8 × 10<sup>−11</sup>) | +33.2 (3.2 × 10<sup>−17</sup>) |
|  | 0.7 | −1.8 (0.035) | +4.7 (0.0013) | +8.5 (1.5 × 10<sup>−7</sup>) | +23.7 (1.7 × 10<sup>−14</sup>) |
|  | 1.0 | −1.1 (0.012) | +4.5 (5.3 × 10<sup>−4</sup>) | +7.5 (9.5 × 10<sup>−7</sup>) | +18.4 (3.0 × 10<sup>−14</sup>) |
| eldBETA | 0.3 | +14.2 (8.4 × 10<sup>−12</sup>) | +28.1 (2.4 × 10<sup>−13</sup>) | +16.9 (2.6 × 10<sup>−14</sup>) | +31.8 (1.6 × 10<sup>−14</sup>) |
|  | 0.5 | +5.5 (7.3 × 10<sup>−4</sup>) | +11.6 (2.3 × 10<sup>−4</sup>) | +7.6 (1.4 × 10<sup>−6</sup>) | +16.2 (9.5 × 10<sup>−8</sup>) |
|  | 0.7 | +1.2 (0.52) | +2.6 (0.16) | +4.9 (9.2 × 10<sup>−4</sup>) | +8.4 (5.9 × 10<sup>−5</sup>) |
|  | 1.0 | +1.1 (0.40) | +1.7 (0.28) | +4.1 (3.8 × 10<sup>−4</sup>) | +6.0 (8.3 × 10<sup>−4</sup>) |

### S6. Thresholds and speed–accuracy curves under dynamic stopping

Table S6 lists the threshold of each method under causal dynamic stopping (CDS) and compares the ITR under CDS with the highest ITR of the same method at fixed windows of 0.3, 0.5, 0.7 and 1.0 s. Fig. S3 shows the mean stopping time and the all-target accuracy at every candidate threshold.

**Table S6:** Thresholds of CDS, and the ITR under CDS compared with that of fixed windows. The threshold of each method was selected on the paired dataset, and on the wearable dataset for eldBETA (Section 4.2 of the main text). Differences are in bits/min, with the uncorrected *p* of a paired two-sided Wilcoxon signed-rank test in parentheses.

| Method | Benchmark | BETA | UCSD | Wearable (wet) | eldBETA |
|---|---|---|---|---|---|
| *Selected threshold θ* |  |  |  |  |  |
| FBCCA | 0.026 | 0.026 | 0.133 | 0.300 | 0.133 |
| pCIR | 0.012 | 0.026 | 0.133 | 0.059 | 0.133 |
| OACCA | 0.026 | 0.026 | 0.300 | 0.300 | 0.300 |
| PILOT-OACCA | 0.026 | 0.026 | 0.133 | 0.133 | 0.133 |
| OAECA-M | 0.059 | 0.059 | 0.300 | 0.300 | 0.300 |
| PILOT-OAECA | 0.026 | 0.026 | 0.133 | 0.133 | 0.133 |
| online TDCA | 0.059 | 0.059 | 0.300 | 0.300 | 0.300 |
| PILOT-OTDCA | 0.026 | 0.026 | 0.133 | 0.133 | 0.133 |
| *Highest fixed-window ITR (bits/min)* |  |  |  |  |  |
| OACCA | 175.1 | 125.1 | 96.8 | 96.6 | 87.2 |
| PILOT-OACCA | 178.3 | 134.3 | 105.6 | 101.3 | 89.9 |
| OAECA-M | 179.7 | 138.7 | 102.4 | 99.0 | 92.0 |
| PILOT-OAECA | 180.0 | 139.9 | 105.2 | 101.9 | 92.4 |
| online TDCA | 166.9 | 120.4 | 93.6 | 79.4 | 81.7 |
| PILOT-OTDCA | 181.0 | 139.0 | 107.2 | 103.0 | 90.1 |
| *ITR under CDS minus highest fixed-window ITR* |  |  |  |  |  |
| OACCA | +15.4 (5.1 × 10<sup>−4</sup>) | +6.0 (0.026) | +0.5 (0.7) | −4.2 (0.0025) | +4.2 (0.0066) |
| PILOT-OACCA | +27.8 (2.9 × 10<sup>−7</sup>) | +14.1 (2.8 × 10<sup>−6</sup>) | +12.1 (0.084) | −2.0 (0.47) | +9.6 (1.5 × 10<sup>−6</sup>) |
| OAECA-M | +8.2 (1.1 × 10<sup>−6</sup>) | +5.2 (6.0 × 10<sup>−10</sup>) | +0.8 (0.084) | −9.8 (4.0 × 10<sup>−9</sup>) | +3.4 (0.075) |
| PILOT-OAECA | +28.8 (1.4 × 10<sup>−7</sup>) | +14.4 (3.6 × 10<sup>−5</sup>) | +13.0 (0.049) | −10.6 (5.3 × 10<sup>−6</sup>) | +8.8 (1.9 × 10<sup>−5</sup>) |
| online TDCA | +5.0 (1.6 × 10<sup>−5</sup>) | +1.4 (1.1 × 10<sup>−5</sup>) | +1.0 (0.16) | +0.2 (0.69) | +4.5 (0.0046) |
| PILOT-OTDCA | +26.8 (2.9 × 10<sup>−10</sup>) | +12.4 (0.0036) | +10.8 (0.23) | −1.4 (0.62) | +7.9 (4.7 × 10<sup>−4</sup>) |

**Figure S3:**
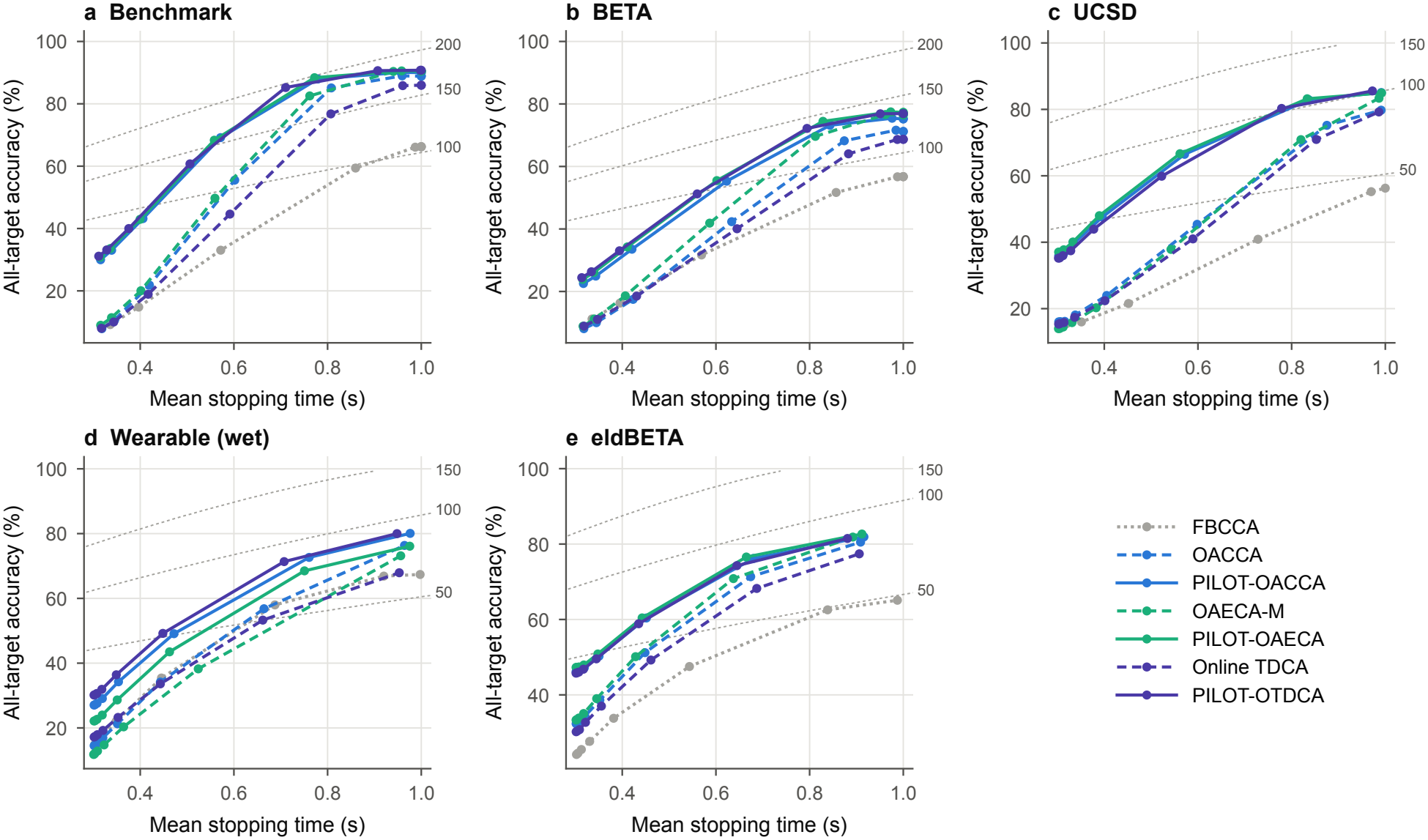
Speed–accuracy curves under causal dynamic stopping. PILOT moved the curves of all three hosts upwards on all five datasets. Each point is one of the eight candidate thresholds *θ*, with the mean stopping time on the horizontal axis and the all-target accuracy on the vertical axis, both averaged across subjects. Dotted lines are contours of equal ITR, labeled on the right in bits/min. (a) Benchmark, *n* = 35; (b) BETA, *n* = 70; (c) UCSD, *n* = 10; (d) Wearable (wet), *n* = 102; (e) eldBETA, *n* = 100.

### S7. Computational cost

The additional cost of PILOT came mainly from the re-estimation of the teacher and grew slowly with the number of past trials. Table S7 lists the processing time of each step. Times start from the preprocessed trial and were measured on an Intel Core i7-13700KF CPU with the system otherwise idle. Of the 15.0 ms that the teacher needs per trial, 2.6 ms were spent on its FBCCA scores and almost all of the rest on its re-estimation, because scoring a trial with Eq. (2) requires only *K* correlations per target. In a separate run with longer histories, formed by concatenating the trials of several test subjects, one re-estimation took 139, 154, 182 and 244 ms with 120, 230, 480 and 960 past trials, growing linearly by about 0.13 ms per past trial. Even with 960 past trials, about 16 min of use at one selection per second, it amounted to 24 ms per trial when spread over ten trials.

**Table S7:**
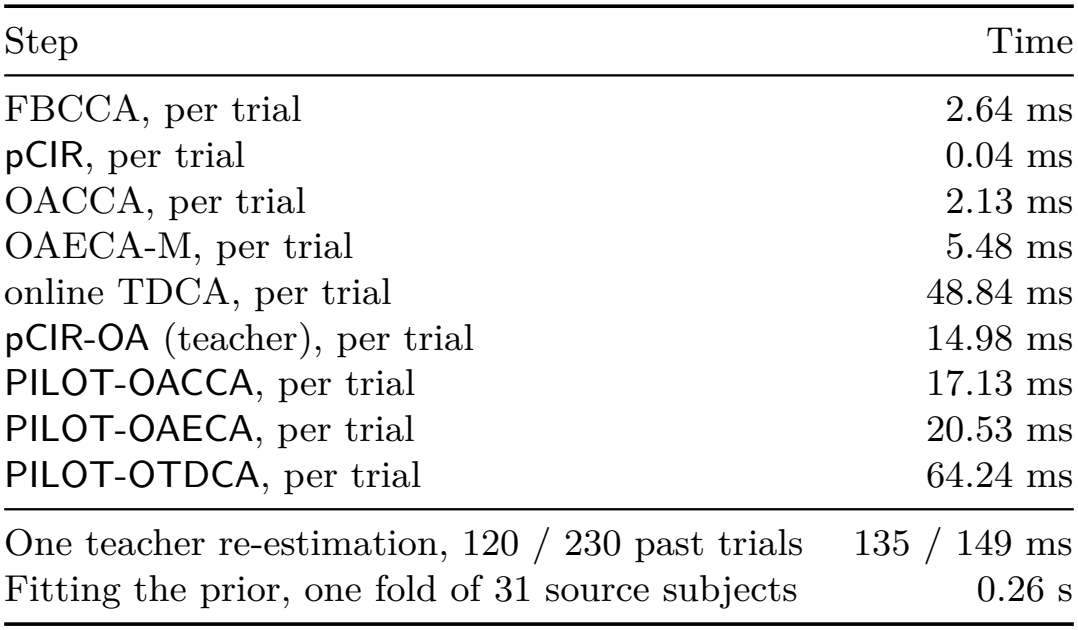
Processing time on one CPU thread for the 240 trials of one Benchmark subject at 0.5 s, median of three repetitions. Per-trial times of the methods with the teacher include its FBCCA scores and its re-estimation every ten trials; preprocessing and score fusion, a sum of two standardized score vectors, are not included.

### S8. Conditions of use of the prior

The prior applies to stimulus sets recorded with the same setup as the source data and with frequencies inside the seen band. This section first quantifies the loss caused within this range by the absence of the unseen targets from the source data. It then examines time alignment, the recording setup, the electrode type and frequencies beyond the band, and finally whether the gain can be predicted before use.

#### Effect of missing source data for the unseen targets

Within the seen band, the absence of the unseen targets from the source data had little effect on PILOT. To measure this effect, we fitted the prior on all targets of the source subjects, an upper bound not available in practice. At 0.5 s, the upper-bound prior changed the unseen-target accuracy of PILOT-OAECA by only *−*0.2, +1.5, +2.2 and +1.3 points on Benchmark, BETA, UCSD and the wearable dataset (*p* = 0.74, 0.0014, 0.11 and 0.059). The zero-calibration pCIR changed by *−*0.1 and +0.6 points on Benchmark and BETA (*p* = 0.98 and 0.10), where an unseen frequency lies 0.2 Hz from the nearest seen one, and rose by 2.8 and 7.5 points on UCSD and the wearable dataset (*p* = 0.26 and 4.5 × 10^−9^), where it lies 0.5 Hz away. With wider spacing, the prior used alone can thus lose more accuracy; on the wearable dataset, PILOT reduced this loss from 7.5 to 1.3 points.

#### Time alignment

The templates of the prior are phase-locked and therefore require accurate timing. Fig. S4 shows the unseen-target accuracy of the zero-calibration pCIR and of FBCCA on Benchmark when the test window is shifted relative to the window used to fit the prior. A shift of *±*12 ms reduced the accuracy of pCIR by about 27 points, close to chance, whereas FBCCA was nearly unaffected. A 12 ms shift moves a 20 Hz component by about 90^◦^, the phase step between neighboring JFPM targets.

**Figure S4:**
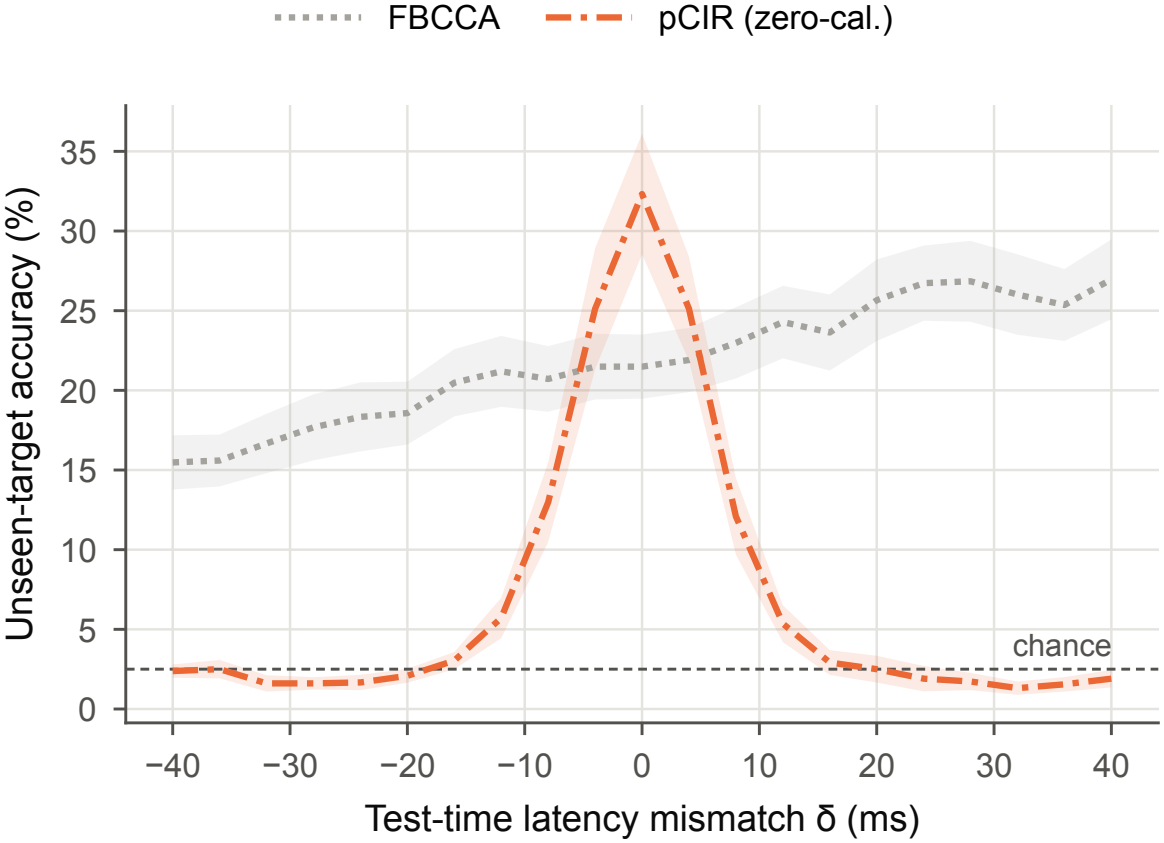
Unseen-target accuracy on Benchmark at 0.5 s when the analysis window of the test subject is shifted by *δ* relative to the window used to fit the model. Phase-locked templates required accurate timing. Bands are *±*1 standard error of the mean across subjects (*n* = 35).

#### Per-trial latency search

Within one recording setup, correcting the alignment trial by trial brought only a small improvement. The teacher scored each trial at window offsets *δ ∈ {−*4, 0, +4*}* ms and kept the maximum score, both for its output and for its pseudo-labels. On Benchmark, the same search raised the zero-calibration pCIR by 2.5 points at 0.5 s and 6.7 points at 0.7 s (*p* = 0.041 and *p* = 1.5 × 10^−4^), and we therefore tested it inside the teacher on three other datasets. Over the four windows from 0.3 to 1.0 s, the search raised the teacher on its own, pCIR-OA, by 0.8 to 1.4, 0.7 to 2.8 and 3.0 to 6.0 points on BETA, UCSD and the wearable dataset, but PILOT-OAECA by only 0.4 to 1.1, 0.3 to 1.7 and 1.8 to 2.7 points. The latter gains were significant at every window on the wearable dataset (all *p <* 0.003), only at 1.0 s on BETA (*p* = 0.0014), and at no window on UCSD (*p ≥* 0.21). Each of the three offsets was chosen in 26 to 44% of the trials and none dominated, which argues against a marked systematic misalignment within a recording setup. Because the improvement was small, PILOT does not include the search.

#### Transfer across datasets

The prior must be fitted within the same recording setup. Fitted on Benchmark and frozen, pCIR recognized only 3.3% of the unseen-target trials on BETA, against a chance level of 2.5%, and even with an additional estimate of a user-specific latency shift, pCIR-OA recognized only 10.7%, 19.0 points less than OACCA (*p* = 2.4 × 10^−11^). The fundamental and the second harmonic implied different latency differences, *−*36 and *−*13 ms, so no single time shift could align the two datasets. Even with the overall shift that maximized its all-target accuracy, pCIR reached only 11.0% over all targets, below the 22.7% of FBCCA.

#### Dry recordings

On the dry-electrode recordings of the wearable dataset, PILOT was no longer effective. At 0.5 s, the unseen-target accuracy was 22.5% for FBCCA and 21.3% and 17.2% for OACCA and OAECA-M, so both hosts were below FBCCA, and pCIR reached only 11.3%, close to the chance level of 8.3%. Label replacement lowered OACCA and OAECA by 7.2 and 3.7 points (*p* = 2.2 × 10^−6^ and *p* = 0.0038), and PILOT-OAECA was 4.2 points below OAECA-M (*p* = 5.1 × 10^−7^). The prior could not be aligned with these recordings. The latency shift that best aligned each subject with the prior was spread almost uniformly, with an interquartile range of *−*36 to +19 ms against *−*4 to +4 ms for wet electrodes. Even when the best shift of each subject was chosen with the true labels, the all-target accuracy of pCIR rose only from 9.6% to 13.3%. Latency differences were therefore not the only cause, and the lower signal quality of dry electrodes may also have made the prior fail.

#### Frequencies beyond the seen band

The prior generalized to unseen frequencies between seen ones but not beyond the seen band. When the ten highest frequencies of Benchmark and BETA, from 14.0 to 15.8 Hz, and the three highest of UCSD and the wearable dataset were unseen, pCIR was 17.6, 17.2, 8.2 and 25.1 points below FBCCA on the four datasets (*p* = 0.17 on UCSD and *p <* 10^−5^ elsewhere) and recognized only 4.7% of the unseen-target trials on Benchmark. PILOT-OAECA was 25.1 and 5.4 points below OAECA-M on Benchmark and BETA (*p* = 2.6 × 10^−6^ and 0.020), and 8.5 and 3.0 points above it on UCSD and the wearable dataset (*p* = 0.32 and 0.0025).

#### Predicting the gain from source subjects

A gain predicted from source data alone would show before use whether PILOT suits a new system. We replayed the full method on held-out source subjects in three presentation orders and scored only their seen targets. Across the 40 folds of Benchmark, BETA, UCSD and the wearable dataset, the gain predicted in this way was not significantly correlated with the gain of the test subjects (Spearman *ρ* = *−*0.18, *p* = 0.28).

